# Inflammatory hematopoiesis contributes to intestinal inflammation and is modulated by common therapy

**DOI:** 10.64898/2026.12.02.770946

**Authors:** Chenyang Jiang, JinGyu Cheong, Muxue Du, Michelle Him Li, Andrew Song, Noelia Boldizsar, David J. Zurowski, Lucinda Paddock, Julian Daniel Sunday Willett, Erika Hissong, Alexia Martínez de Paz, Michael J. Bale, Andrew W. Daman, Reshma Ramaiah, Nancy Tran, Dana J. Lukin, Randy S. Longman, Steven Z. Josefowicz, Rachel E. Niec

## Abstract

Inflammatory diseases frequently present with manifestations across multiple organ systems and remain difficult to treat, suggesting the involvement of systemic and entrenched inflammatory programs. Crohn’s disease (CD), a chronic gastrointestinal disorder with systemic involvement^1,2^, exemplifies these features. While mature immune cells in affected tissues have been extensively characterized^3–7^, whether inflammatory adaptations in immune progenitor cells contribute to CD disease pathogenesis and persistence remains unclear. Here, we characterize the transcriptional and epigenetic programs of hematopoietic stem and progenitor cells (HSPCs) and mature immune cells from healthy individuals and individuals with CD before and after tumor necrosis factor (TNF)-blocking therapy. CD was marked by pronounced alterations in HSPCs, including features associated with loss of quiescence, metabolic activation, epigenetic priming of inflammatory and stress-responsive programs, and biased myeloid differentiation. Parallel analyses in a mouse colitis model revealed shared molecular features of HSPC reprogramming and demonstrated that inflammation-experienced HSPCs drive exaggerated inflammatory responses and colitis upon transplantation. Notably, CD-associated progenitor states substantially overlapped with inflammatory cytokine-responsive programs, including metabolic activation and loss of quiescence that were selectively attenuated by TNF blockade. These results establish HSPC as a prominent and treatment-responsive cellular reservoir of inflammation in human inflammatory disease.

## Main

Inflammatory bowel disease (IBD), including Crohn’s disease (CD), is a chronic inflammatory disorder of the gastrointestinal tract driven by a complex interplay of genetic predisposition, environmental exposures, microbial dysbiosis, and dysregulated immune responses^8^, yet its pathogenesis remains incompletely understood. Although intestinal inflammation is the clinical hallmark, CD frequently presents with systemic manifestations^1^, as observed in many inflammatory conditions. Previous work has documented coordinated compositional and transcriptional changes of mature immune cells within inflamed tissues and in circulation in CD^3,4,9,10^, indicating the presence of a systemic and durable inflammatory signature. However, whether these CD-associated immune programs observed in mature immune cells originate from changes at earlier stages of immune cell development remains unclear.

The bone marrow (BM) niche, the primary site of hematopoiesis and immune cell production in adults, integrates systemic cues to regulate hematopoietic stem cell quiescence, lineage commitment, and immune output. Inflammatory signals can alter lineage fate and imprint hematopoietic stem and progenitor cells (HSPCs) with transcriptional, epigenetic, and metabolic reprogramming that can be transmitted to their progeny^11,12^. While such innate immune memory can be protective during infection, activation of these programs may become maladaptive in chronic inflammation^13–15^. Whether comparable progenitor reprogramming occurs in human inflammatory disease such as CD, and whether it contributes to pathogenic inflammation, remains unknown.

Intriguingly, in individuals with severe, refractory CD who have failed available therapies, autologous hematopoietic stem cell transplantation restores homeostatic intestinal macrophage populations and induces clinical benefit, providing proof-of-principle that resetting hematopoietic progenitors can reprogram downstream tissue myeloid lineages^16^. These observations raise the possibility that CD-associated inflammatory programs observed in circulating and tissue-resident immune cells may involve a contribution from hematopoietic progenitors. Furthermore, whether commonly used therapies, including tumor necrosis factor (TNF) blockade^1^, modulate altered programs within HSPCs and thus whether this compartment represents a relevant therapeutic target, remains unexplored.

Recent studies have established that rare circulating HSPCs (cHSPCs) reflect the diversity of BM progenitors and provide a tractable system to interrogate hematopoietic alterations in human disease, including COVID-19, sepsis, cancer immunotherapy, aging, and hematopoietic disorders^17–21^. Accordingly, we constructed a high-resolution single-cell multi-omic atlas of cHSPCs and their progeny in CD, including paired samples before and after anti-TNF therapy, enabling systematic interrogation of hematopoietic reprogramming in chronic intestinal inflammation. We found that CD was characterized by quantitative shifts in progenitor subsets, extensive transcriptional and epigenetic rewiring, and activation of TNF-driven programs, which were attenuated following TNF blockade. Complementary analyses in a mouse model of colitis revealed conserved progenitor reprogramming, with inflammation-experienced HSPCs generating inflammatory progeny that exacerbated disease upon transplantation. Overall, these findings establish that altered hematopoiesis in CD is not merely a consequence of chronic inflammation but a potential driver of pathogenic inflammation, and identify cytokine-mediated progenitor programs as a relevant therapeutic target linking hematopoietic reprogramming to disease.

### Alterations among HSPCs and mature immune cells in Crohn’s disease

To investigate how immune progenitor cells and their mature progeny are altered transcriptionally and epigenetically in individuals with CD, we applied Progenitor Input Enrichment Sequencing (PIE-Seq)^17^ to profile rare CD34^+^ cHSPCs (enriched from ∼0.05% in PBMCs to ∼15%) alongside mature immune cells, using paired single-nucleus RNA and ATAC sequencing in a cohort of 20 individuals with previously untreated CD (**Fig. 1a**). Sixteen matched samples were collected before and after anti-TNF therapy, with a median treatment duration of 3 months (range: 2-6 months) at the second sampling timepoint (**Extended Data Fig. 1a**). A reference cohort of demographically similar healthy controls (HC, *n* = 7) was analyzed for comparative purposes (**Extended Data Table 1**), and PBMC samples from 8 additional individuals with inflammatory intestinal disease were included to improve cell cluster annotations and molecular feature attributions. Collectively, a total of 145,248 cells were profiled (**Fig. 1b**, **Extended Data Fig. 1b**). Thirteen mature immune cell populations and HSPCs were annotated for each individual using canonical marker genes^17,21,22^, including *MEIS1* and *CD34* for HSPCs (**Extended Data Fig. 1c-d**). PBMC subtype frequency analysis excluding HSPCs revealed comparable percentages of most mature immune cell subsets across individuals with CD and HC, though with significant decrease in CD14^+^ monocytes in CD (**Extended Data Fig. 1e**), consistent with previous observations^23,24^.

**Figure 1:**
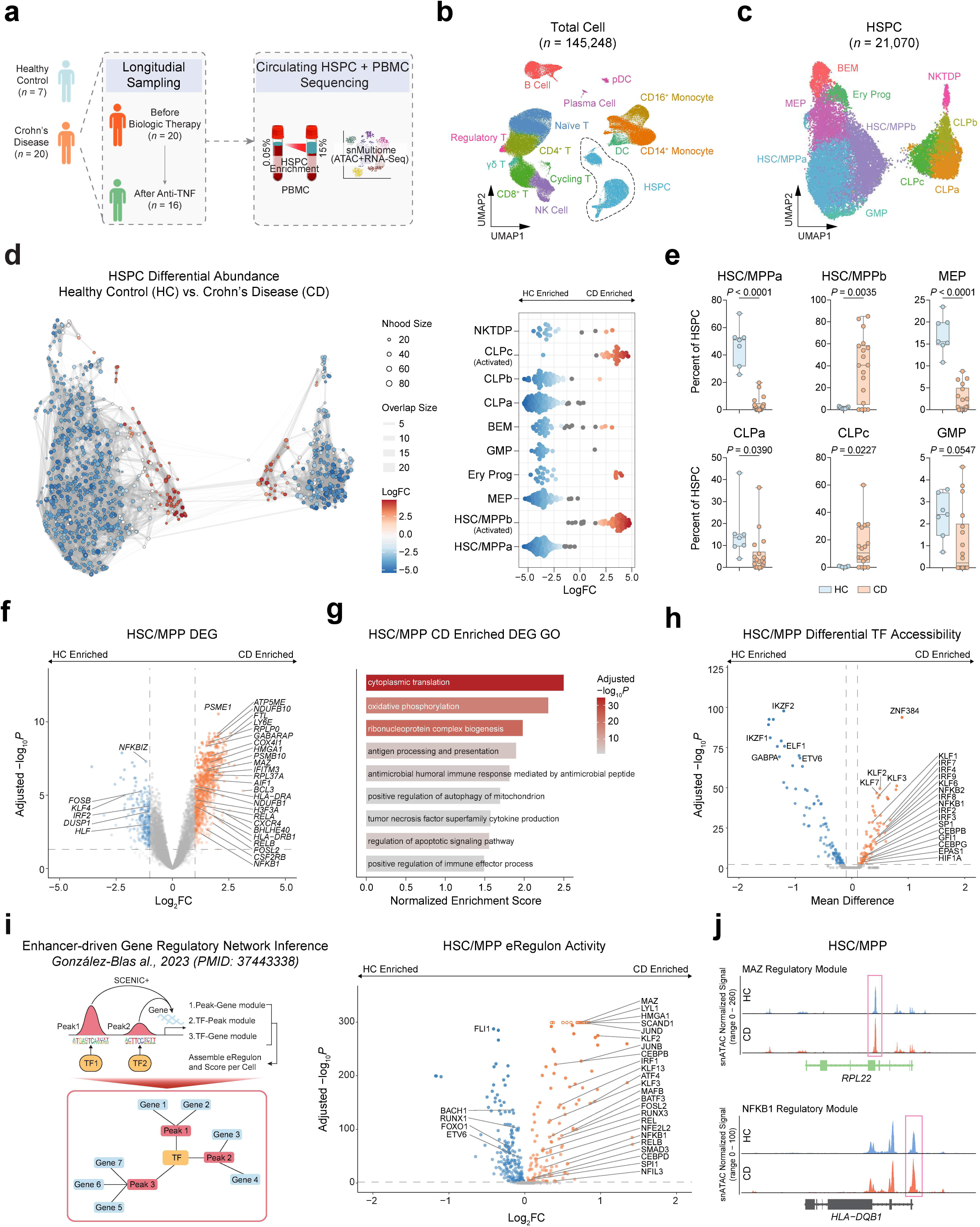
Crohn’s disease alters hematopoiesis with chronic epigenetic and transcriptional changes in HSPCs. (a): Schematic overview of the clinical cohorts and PIE-Seq workflow. (b-c): UMAP embeddings of integrated snRNA-Seq from total cells (b) and HSPCs (c) with cell type annotations. DC, dendritic cell; NK cell, natural killer cell; pDC, plasmacytoid dendritic cell. HSC/MPP, hematopoietic stem cells/multipotent progenitors; MEP, megakaryocyte-erythroid progenitors; Ery Prog, erythroid progenitors; GMP, granulocyte-monocyte progenitors; BEM, basophil-eosinophil-mast cell progenitors; CLP, common lymphoid progenitors; NKTDP, natural killer cell, T cell and DC progenitors. (d): MiloR^25^ analysis of HSPC neighborhoods (left), colored by logFC in abundance between HC and CD. Each dot represents a MiloR neighborhood, with dot size indicating the number of cells per neighborhood. Line width indicates the number of shared cells between neighborhoods. Swarm plot (right) displays logFC of MiloR neighborhoods across annotated HSPC subsets. (e): Proportions of selected HSPC subpopulations from each study participant. (f): Volcano plot of differentially expressed genes (DEGs) in HSC/MPP between HC and CD. Dashed vertical lines indicate |log_2_FC| > 1 and the dashed horizontal line indicates an adjusted *P* < 0.05. (g): Bar plot of curated GO terms of CD-enriched DEGs in HSC/MPP, ranked by normalized enrichment scores. Normalized enrichment score indicates the degree of GO term enrichment normalized for gene-set size. DEGs were defined by log_2_FC > 0 and adjusted *P* < 0.05, and GO terms were filtered at adjusted *P* < 0.05. (h): Volcano plot of differential TF motif accessibility in HSC/MPP between HC and CD. Dashed vertical lines indicate |mean difference| > 0.1, and the dashed horizontal line indicates an adjusted *P* < 0.01. Mean difference corresponds to the average differences in chromVAR^31^ motif accessibility scores. (i): Schematic of the SCENIC+ workflow^32^ linking TF motifs in accessible chromatin to target genes, assembling eRegulons, and scoring their activity per cell (left). Volcano plot of differential eRegulon activity in HSC/MPP from HC versus CD (right). Representative eRegulons with concordantly increased enhancer accessibility and target gene expression (+/+ eRegulons) are labeled. The dashed line indicates an adjusted *P* < 0.01. Open circles denote eRegulons with adjusted *P* values reported as 0, capped at -log_10_*P* = 300 for visualization. (j): Representative genome browser tracks illustrate chromatin accessibility in HSC/MPP from HC and CD spanning the *RPL22* and *HLA-DQB1* cis-regulatory loci within CD-enriched +/+ eRegulons. (e): Two-tailed unpaired *t*-tests; (f): pseudo-bulk DEG analysis using edgeR with Benjamini–Hochberg correction; (g): permutation test with Benjamini–Hochberg correction; (h/i): two-sided Wilcoxon rank-sum test, adjusted by Bonferroni correction. FC, fold change. Data are individual data points with median (centre line) ± first and third quartiles (box limits) (e).

To directly assess progenitor-level changes, we then analyzed 21,070 HSPCs retained after stringent filtering (**Fig. 1c, Extended Data Fig. 2a**). HSPC clusters were annotated based on known marker genes^17,21,22^, in-depth subcluster marker gene analysis, literature review, and comparative dataset queries (see **Methods** and below), resulting in 7 populations: hematopoietic stem cells/multipotent progenitors (HSC/MPP; and subclusters HSC/MPPa-b), megakaryocyte-erythroid progenitors (MEP), erythroid progenitors (Ery Prog), granulocyte-monocyte progenitors (GMP), basophil-eosinophil-mast cell progenitors (BEM), common lymphoid progenitors (CLP; CLPa-c), and natural killer cell, T cell and DC progenitors (NKTDP) (**Fig. 1c**, **Extended Data Fig. 2b**). Closer inspection of progenitor clusters revealed marked transcriptional divergence within both the HSC/MPP and CLP compartments. In particular, HSC/MPPb and CLPc exhibited a shared shift toward increased biosynthetic and metabolic activity compared with HSC/MPPa and CLPa-b, respectively, characterized by enrichment of pathways related to cytoplasmic translation (e.g., *RPL18A*, *EEF2*) and oxidative phosphorylation (OXPHOS; e.g., *COX4I1, NDUFS5*) (**Extended Data Fig. 2b-c**). These populations are hereafter referred to as “activated” HSC/MPP and CLP.

To assess CD-associated changes in progenitor composition, we compared HSPC subset distributions between individuals with CD and HC using MiloR^25^-based differential abundance testing. This analysis revealed coordinated shifts across multiple progenitor compartments, with the most pronounced differences observed within the HSC/MPP and CLP populations (**Fig. 1d**). Specifically, CD-enriched neighborhoods predominantly corresponded to biosynthetically and metabolically activated HSC/MPPb and CLPc populations. In contrast, neighborhoods mapped to HSC/MPPa and CLPa-b were reduced in CD. Decreased abundance of GMP and MEP was also observed in CD, with the latter consistent with the high prevalence of anemia among these individuals^26^. Consistent with these results, subject-level frequency analysis demonstrated significantly decreased proportions of HSC/MPPa, CLPa, and MEP populations in CD compared to HC, whereas frequencies of HSC/MPPb and CLPc were increased (**Fig. 1e**). Together, these concordant and significant differences in HSPC populations indicate quantitative changes in hematopoietic output and biased immune progenitor differentiation in CD, featuring prominent expansions of “activated” HSC/MPP and CLP populations.

Given the pronounced expansion and transcriptional activation of HSC/MPPb in CD, we focused on the early progenitor HSC/MPP compartment to define alterations in core hematopoietic programs, including transcriptional and epigenetic features. To define transcriptional programs associated with HSC/MPPb expansion in CD, we performed differential gene expression analysis comparing HSC/MPP from individuals with CD and HC (**Fig. 1f**). CD-enriched HSC/MPP, corresponding predominantly to the expanded HSC/MPPb state, showed increased expression of genes involved in protein synthesis and mitochondrial metabolism, including translation- and ribosome-associated genes (*RPL0*, *RPL37A*, *PSMB10*) and OXPHOS components (*ATP5ME*, *NDUFB10*, *COX4I1*). In addition, CD HSC/MPP exhibited elevated expression of immune- and stress-responsive regulators, including *BHLHE40*^27–30^, *AIF1*, *BCL3*, *CXCR4*, *HLA-DRA*, *PSME1*, *RELA*, and *NFKB1* (**Fig. 1f-g, Supplementary Table 1**).

We next examined transcription factor (TF) accessibility within the HSC/MPP compartment. ChromVAR^31^ differential chromatin accessibility analysis revealed a shift in TF motif accessibility between HC and CD, with CD-enriched HSC/MPP exhibiting increased accessibility of TFs associated with inflammatory signaling, stress responses, and myeloid priming, including KLF family members (KLF2, KLF3, KLF7), IRF factors (IRF3, IRF7, IRF9), NF-κB components (NFKB1, NFKB2), CEBPB/CEBPG, and HIF1A (**Fig. 1h, Supplementary Table 1**). Consistent with these global TF activity changes, chromatin profiling revealed increased accessibility at genes involved in inflammatory signaling in CD HSC/MPP, including *TRIM14*, *JAK3*, and *MAP4K4*, compared with HC (**Extended Data Fig. 2d**). Thus, the expansion of HSC/MPPb in CD is associated with coordinated changes in gene expression and chromatin accessibility, encompassing increased biosynthetic and metabolic activity together with enhanced accessibility of TF networks linked to inflammatory signaling, cytokine responsiveness, and lineage priming.

Evidence of epigenetic rewiring in CD HSC/MPP prompted an integrated analysis of single-cell gene expression and chromatin accessibility. We applied an enhancer-driven gene regulatory network (eGRN) approach using SCENIC+^32^ to map TF activity, downstream target genes, and associated enhancers, focusing on enhancer-driven regulons in which TF activity was correlated with coordinated increase in chromatin accessibility and target gene expression (+/+ eRegulons; **Fig. 1i**). This analysis revealed a rewiring of regulatory circuits in HSC/MPP from individuals with CD. Specifically, we observed significantly increased activity of eRegulons regulated by TFs and chromatin-binding proteins associated with inflammatory and stress responsive signaling (e.g., NFκB family members, IRF1, ATF4^33^, BATF3^34^, NFE2L2^35^), immune cell differentiation (e.g., SPI1, CEBPB, KLFs), and chromatin organization and translation (e.g., MAZ^36^, HMGA1, SCAND1) (**Fig. 1i**, **Supplementary Table 1**). Gene ontology (GO) annotations of genes targeted by CD-enriched HSC/MPP eRegulons demonstrated consistent biological programs, with immune-associated eRegulons driven by BATF3, IRF1, and RELB/NFKB1 preferentially targeting genes involved in antigen processing and presentation, innate immune response, cytokine production, and leukocyte-mediated immunity, while eRegulons centered on chromatin-associated and transcriptional regulators such as MAZ, JUND, SCAND1, and HMGA1 were selectively enriched for genes involved in cytoplasmic translation and ribonucleoprotein complex biogenesis. In parallel, HMGA1-, ATF4-, and RELB-regulated eRegulons targeted genes associated with cellular respiration, mitochondrial organization, and negative regulation of programmed cell death (**Extended Data Fig. 2e**). Additionally, increased chromatin accessibility was observed at target genes of CD enriched HSC/MPP eRegulons, including *RPL22* within the MAZ-regulated module and *HLA-DQB1* within the NFKB1-driven eRegulon (**Fig. 1j**), linking TF and enhancer activation to target gene accessibility reinforcing coordinated inflammatory, stress-response, biosynthetic, and metabolic programs in HSC/MPP in CD.

Considering the expansion of CLPc alongside HSC/MPPb and their shared metabolic and biosynthetic activation, we next examined whether the eRegulon programs identified in HSC/MPP were also present in downstream lymphoid progenitors. Similar to HSC/MPP, CLP from individuals with CD exhibited significant enrichment of eRegulons regulated by TFs involved in inflammatory and stress-responsive signaling, chromatin organization, and lineage priming, including JUND, SCAND1, MAZ, HMGA1, KLF family members, IRF1, BATF3, RELB, and NFE2L2 (**Extended Data Fig. 2f, Supplementary Table 1**). Differential eRegulon activity was highly correlated between HSC/MPP and CLP compartments (Pearson *r* = 0.896; **Extended Data Fig. 2g**). Notably, the shared CD-enriched eRegulons were most strongly active in HSC/MPPb and CLPc compared with other HSPC subsets (e.g., MAZ and JUND eRegulons; **Extended Data Fig. 2h**), suggesting that regulatory programs associated with expanded HSC/MPPb may be maintained during lymphoid commitment.

### Acute colitis drives HSPC alterations in mice

Given the complex interplay of genetic and environmental factors underlying IBD and its chronic nature in humans, we employed the model of dextran sulfate sodium (DSS)-induced colitis in mice to determine if intestinal inflammation can directly alter HSPC phenotypes recapitulating some features of altered hematopoiesis in human CD. This model has been previously shown to expand HSPCs *in vivo*^37–39^. Mice were treated with 2.5% DSS in drinking water for 7 days, resulting in hallmark signs of colitis including reduced colon length and weight loss (**Extended Data Fig. 3a**). Analysis of inflammatory and immune-related proteins from control and DSS-treated mice identified several factors significantly enriched in the BM of colitis mice, including TNF, IL-12p70, IL-6, GM-CSF, and CCL2 (with TNF, IL-6, CCL2 also elevated in colon homogenates) (**Fig. 2a-b**). These factors are known to drive inflammatory signaling, hematopoietic activation, and immune cell recruitment, and have been identified as major therapeutic targets in colitis or other inflammatory diseases^1,40^. In parallel, DSS administration resulted in marked expansions in total counts of HSC/MPP (Lineage^-^ CD86^+^ c-Kit^+^ cells [L86K])^41^, as well as myeloid progenitors, including MPP3, common myeloid progenitors (CMP), and GMP. Within the lymphoid compartment, DSS treatment increased MPP4 abundance, while no significant changes were detected at the CLP stage. Notably, evident expansion at the level of more differentiated innate lymphoid cell progenitors (ILCP)^42^ was observed (**Fig. 2c**, **Extended Data Fig. 3b-c**). Consistently, the frequencies of HSC/MPP (among Lineage^-^), CMP (among Lineage^-^ c-Kit^+^), GMP (among Lineage^-^ c-Kit^+^), and ILCP (among CD45^+^) were also significantly altered (**Extended Data Fig. 3d**), indicating changes in lineage potential across both myeloid and lymphoid compartments as a consequence of DSS-induced colitis.

**Figure 2:**
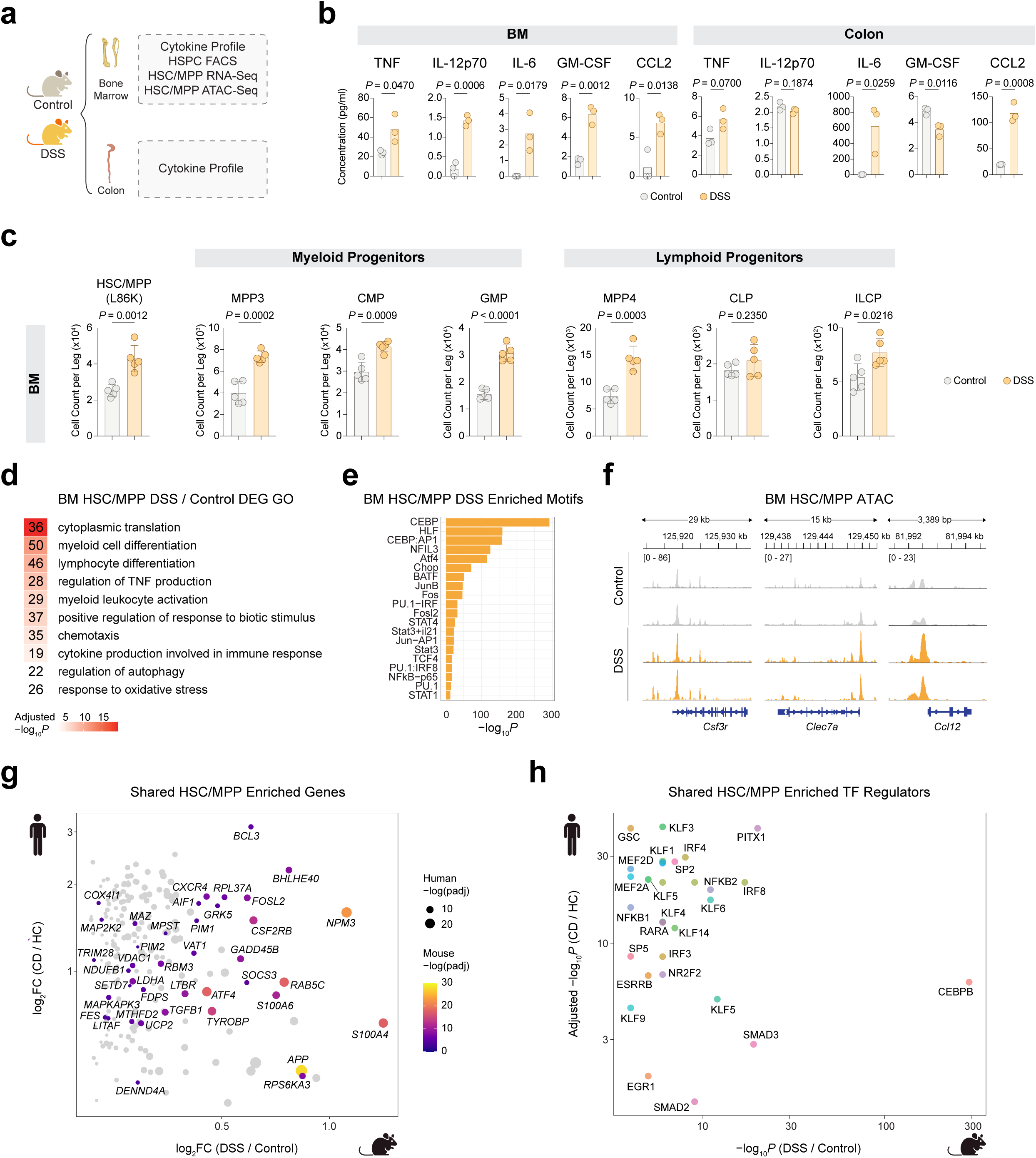
Acute colitis drives HSPC alterations associated with distinct cytokine and chemokine circuits. (a): Schematic overview of the experimental designs in (b-f) for control and DSS-treated mice. (b): Concentrations of the specified protein analytes in BM sera and colon homogenates from control and DSS-treated mice. Open circles represent values below the lower limit of quantitation. *n* = 3 mice per group. One experiment. (c): Numbers of indicated BM HSPC populations from control and DSS-treated mice. *n* = 5 mice per group. Representative of two independent experiments. (d): GO terms for genes significantly upregulated in BM HSC/MPP (L86K) from DSS-treated mice compared to controls. Curated GO terms ranked by adjusted *P* values. DEGs were defined by log_2_FC > 0 and adjusted *P* < 0.05, and GO terms were filtered at adjusted *P* < 0.05. *n* = 3 samples per group, each sample pooled from 3 mice. (e): HOMER^72^ motifs identified in chromatin regions with significantly increased accessibility in HSC/MPP (L86K) from DSS-treated mice compared to controls. Curated motifs ordered by *P* values. TF motifs were filtered at *P* < 0.01. *n* = 2-3 mice per group. (f): Genome browser tracks of ATAC-Seq signals at *Csf3r*, *Clec7a*, and *Ccl12* in BM HSC/MPP (L86K) from 2 control and 2 DSS-experienced mice. (g): Scatterplot of shared HSC/MPP-enriched genes (adjusted *P* < 0.05) between human CD (y-axis: log_2_FC, CD vs. HC) and DSS-treated mice (x-axis: log_2_FC, DSS vs. control). (h): Scatterplot of enriched TF regulators in HSC/MPP from human CD (y-axis: ChromVAR activity, adjusted *P* < 0.05) and DSS-treated mice (x-axis: HOMER enrichment of positively regulated ATAC peaks, *P* < 0.01). (b/c): Two-tailed unpaired *t*-tests; (d): Wald test, adjusted by Benjamini-Hochberg FDR procedure (DEGs); one sided hypergeometric test, adjusted by Benjamini-Hochberg FDR procedure (GO enrichment); (e): one sided hypergeometric test. Data are individual data points with mean (b) or mean ± s.d. (c).

Consequently, we focused on elucidating the gene expression program and chromatin accessibility changes underlying colitis-induced hematopoietic rewiring in mice, with a focus on the HSC/MPP population to define molecular programs that instruct stem cell states and lineage bias while analyzing a more homogeneous population of early progenitors. To this end, we performed bulk RNA-Seq and ATAC-Seq on sorted HSC/MPP from BM of control and DSS-treated mice (**Fig. 2a, Extended Data Fig. 4a**). Principal component analysis (PCA) of RNA-Seq data revealed distinct global transcriptional profiles in HSC/MPP from DSS-treated versus control mice (**Extended Data Fig. 4b**). Importantly, differentially upregulated genes in HSC/MPP from DSS-treated mice were significantly enriched for GO terms related to translation (e.g., *Rplp1*, *Rpl7a*, *Eif4g1*, *Eef1a1*), myeloid and lymphocyte differentiation (e.g., *Csf1r, Cebpb, Spib, Pou2f2, Tcf7, Id2*), TNF production (e.g., *Bcl3, Pim2, Mapk8*), response to bacterium (e.g., *Tlr13, Clec7a*), chemotaxis (e.g., *Ccr2, Cxcr4, Ccl5*), response to oxidative stress (e.g., *Nrp1, Aldh3b1*^43,44^), and autophagy (e.g., *Dram1, Tsc1*^45,46^) (**Fig. 2d, Extended Data Fig. 4c, Supplementary Table 2**). PCA of ATAC-Seq data similarly revealed distinct chromatin accessibility profiles in BM HSC/MPP from DSS-treated mice compared to controls (**Extended Data Fig. 4d**). Motif enrichment analysis of regions with increased accessibility in DSS-treated HSC/MPP identified TF motifs associated with myelopoiesis (e.g., CEBP family^47^), ILC differentiation (e.g., NFIL3^48,49^), cellular stress responses (e.g., ATF4) and inflammatory signaling (e.g., AP-1 components, NF-κB-p65, IRFs) (**Fig. 2e**). Consistent with gene expression analysis, GO analysis of genes annotated to highly accessible regions in DSS-experienced HSC/MPP revealed enrichment for pathways including chemotaxis (e.g., *Ccl12*, *Cxcl11*, *C3ar1*, *Cd44*, *Cmklr1*), immune response-activating signaling (e.g., *Clec7a*, *Tlr2*, *Il1b*, *Irf2, Tnfrsf1b*, *Syk*, *Aim2*), response to oxidative stress (e.g., *Map3k5, Nfe2l2, Ncf2*), and myeloid cell differentiation (e.g., *Csf3r*, *Cebpd*, *Cd14, Bcl11a*), (**Fig. 2f, Extended Data Fig. 4e-f, Supplementary Table 2**).

Previous studies have established TNF as a central driver of stress hematopoiesis, activating HSCs via NF-κB pathways, promoting cell survival while enforcing quiescence exit, and skewing differentiation toward myeloid lineages^50–52^. Following our observations that colitis induces elevation of TNF in the BM and programs of inflammatory activation, loss of quiescence, and biased differentiation in HSCs, we asked whether transcriptional programs in colitis-experienced HSC/MPP align with cytokine-responsive gene programs. Genes upregulated in DSS-experienced HSC/MPP overlapped with those in HSCs induced by acute TNF exposure *in vivo*^51^, regulating pathways related to innate immune activation and myeloid priming (e.g., *Cybb, Ccl5, Ccr2, Hck, Fgr, Csf2rb2, Gbp5, Ncf1*), TNF/cytokine-mediated inflammatory signaling (e.g., *Bcl3*, *Fosl2*, *Socs3*, *Cebpd*, *Il10ra, Pim1*), and metabolic adaptation and stress response (e.g., *Bhlhe40*, *Gadd45b*, *Pmaip1*, *Hk2*) (**Extended Data Fig. 4g**). Overall, these findings demonstrated a coordinated transcriptomic and epigenomic response to colitis in BM HSC/MPP, characterized by enhanced differentiation capacity and activation of inflammatory and stress-responsive pathways that intersect with TNF-driven progenitor programs.

Despite major differences between DSS-induced colitis and CD, mouse and human progenitors displayed substantial overlap in transcriptional and regulatory programs. Shared upregulated genes between mouse colitis-experienced HSC/MPP (L86K) and human HSC/MPP in CD included genes involved in inflammatory signaling (e.g., *SOCS3*^53^, *CXCR4*, *BCL3*, *PIM1*), stress/metabolic pathways (e.g., *ATF4*, *BHLHE40*, *MAZ*, *COX4I1*, *NDUFB1*), and translation (e.g., *RBM3, RPL37A, RPS6KA3),* highlighting a core inflammatory–stress-metabolic module consistently activated in both species (**Fig. 2g**). Interestingly, ten genes within the TNF/cytokine-mediated inflammatory and metabolic stress categories, including *BCL3*, *SOCS3*, *FOSL2*, *CSF2RB*, *BHLHE40*, *GADD45B*, *FDPS*, *DENND4A*, *MTHFD2*, and *PIM1*, showed consistent upregulation across mouse colitis, acute TNF exposure, and human CD HSC/MPP (**Fig. 2g, Extended Data Fig. 4g**). This overlap was further reflected at the gene regulatory level, where common TFs were identified to share increased motif accessibility in HSC/MPP, including CEBPB, KLFs IRFs, and NF-κB components (**Fig. 2h**). Together, these observations indicate that cytokine-associated inflammatory, stress-responsive, and metabolic programs in early hematopoietic progenitors are conserved across acute murine colitis and human CD.

### Altered myelopoiesis fuels inflammatory monocyte production in human Crohn’s disease

Having established that HSPCs from individuals with CD and from mice with acute colitis exhibit loss of quiescence and features of stress hematopoiesis, we next investigated whether pro-inflammatory transcriptional and epigenetic programs are shared between progenitors and their differentiated progeny. To further characterize the myeloid compartment, the myeloid cell cluster (**Fig. 1b**) was re-embedded for higher-resolution analysis. This yielded 31,016 myeloid cells, which resolved into 7 subclusters, including dendritic cells, CD16^+^ monocytes, and four transcriptionally distinct CD14^+^ monocyte subsets (CD14^+^ monocyte 1-3 and IL1B^+^ CD14^+^ monocyte) (**Fig. 3a, Extended Data Fig. 5a**). CD14^+^ monocyte 1 expressed high levels of classical monocyte markers, such as *VCAN* and *CREB5*. CD14^+^ monocyte 2 and 3 were enriched for genes characteristic of activated or differentiated monocytes, including *CCR1, SDC2, PPARG, ITGAX,* and *IFITM10*. In addition, IL1B^+^ CD14^+^ monocyte exhibited elevated expression of pro-inflammatory and cytokine-associated genes, such as *IL1B*, *CCL4L2*, *CCL4*, and *STAT4* (**Extended Data Fig. 5b-c**). Pathway enrichment analysis revealed robust activation of inflammatory programs across CD14^+^ monocyte 2/3 and IL1B^+^ CD14^+^ monocyte subsets, including cytokine-mediated inflammatory signaling, complement activation, and apoptosis. Notably, the IL1B^+^ CD14^+^ monocyte population showed the strongest enrichment of TNF–NF-κB and interferon gamma signaling pathways, consistent with a highly inflammatory effector state (**Extended Data Fig. 5d**).

**Figure 3:**
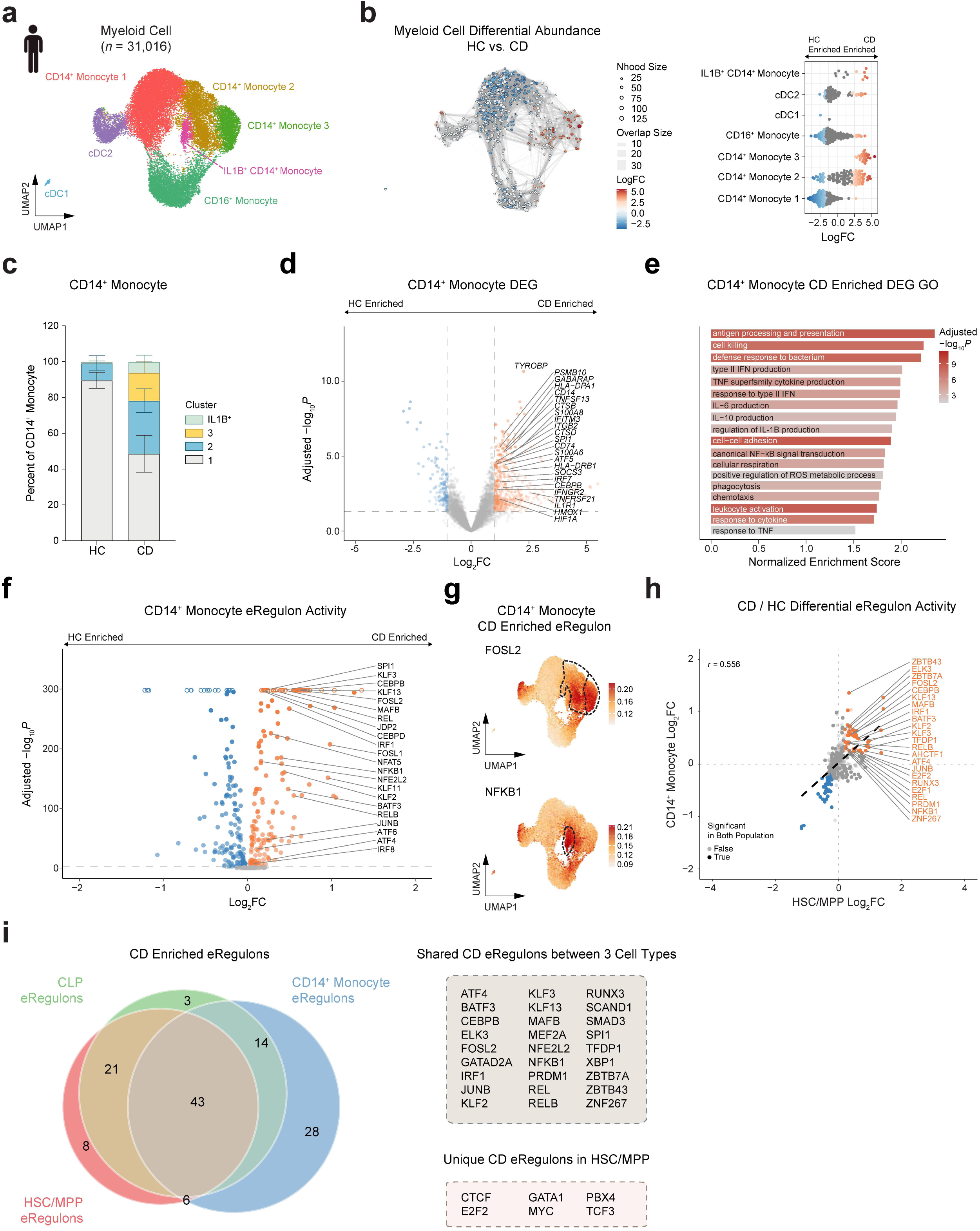
Crohn’s disease rewires myelopoiesis with production of inflammatory monocytes. (a): UMAP embedding of snRNA-Seq data from myeloid cells with subcluster annotations. (b): MiloR analysis of differential myeloid cell neighborhood abundance between HC and CD (left). Swarm plot showing logFC of MiloR neighborhoods across annotated myeloid subsets (right). Other pertinent information is as defined in legend of **Fig.1d**. (c): Stacked bar plot shows the proportions of CD14^+^ monocyte subclusters within the total CD14^+^ monocyte compartment in HC and CD. (d): Volcano plot of DEGs in CD14^+^ monocytes between HC and CD. Dashed vertical lines indicate |log_2_FC| > 1 and the dashed horizontal line indicates an adjusted *P* < 0.05. (e): GO enrichment analysis of CD-enriched DEGs in CD14^+^ monocytes. Selected GO terms are ranked by normalized enrichment scores. DEGs were defined by log_2_FC > 0 and adjusted *P* < 0.05, and GO terms were filtered at adjusted *P* < 0.05. (f): Volcano plot displays differential eRegulon activity in CD14^+^ monocytes from HC versus CD. Representative +/+ eRegulons are labeled. The dashed line indicates an adjusted *P* < 0.01. Open circles denote eRegulons with adjusted *P* = 0, capped at -log_10_*P* = 300 for visualization. (g): Feature plots of FOSL2-regulated (top) and NFKB1-regulated (bottom) +/+ eRegulon activity in myeloid cells. Dashed lines delineate CD14^+^ monocyte subclusters. (h): Scatterplot showing log_2_FC (CD vs. HC) of +/+ eRegulon activity in HSC/MPP (x-axis) and CD14^+^ monocytes (y-axis). Pearson correlation coefficient and linear regression trend line are shown. Adjust *P* < 0.01 was considered significant. (i): Venn diagram of +/+ eRegulons with significantly increased activity in CD compared to HC (log_2_FC > 0; adjusted *P* < 0.01) across HSC/MPP, CD14^+^ monocytes, and CLPs (left). Lists of CD-enriched eRegulons shared by all three cell types, as well as those uniquely enriched in HSC/MPP, are shown (right). (d): Pseudo-bulk DEG analysis by edgeR with Benjamini–Hochberg correction; (e): permutation test with Benjamini–Hochberg correction; (f/h/i): two-sided Wilcoxon rank-sum test, adjusted by Bonferroni correction. Data are shown as mean ± s.e.m. (c).

We next examined whether these transcriptionally distinct myeloid populations were differentially represented in CD. MiloR-based differential abundance analysis revealed pronounced redistribution of the myeloid compartment in CD, with selective expansion of inflammatory CD14^+^ monocytes and depletion of classical populations (**Fig. 3b**). Consistently, individuals with CD had higher frequencies of CD14^+^ monocyte cluster 2 (9.5% in HC vs. 29.6% in CD), cluster 3 (0.0% in HC vs. 15.7% in CD), and the IL1B^+^ subset (0.8% in HC vs. 6.0% in CD), indicating disease-associated expansion of activated and inflammatory monocytes (**Fig. 3c**).

CD14^+^ monocytes from individuals with CD showed robust upregulation of genes involved in inflammatory activation, antigen presentation, and innate immune signaling, including *TYROBP, SPI1, CEBPB, ITGB2*, *HLA-DPA1*, *IFITM3*, *S100A8*, *CTSB*, and *TNFSF13* (**Fig. 3d**, **Supplementary Table 3**). Gene ontology analysis of CD-enriched transcripts revealed strong enrichment of pathways related to antigen processing and presentation, interferon and TNF signaling, cytokine production (including IL-6, IL-10, and IL-1β), phagocytosis, chemotaxis, and metabolic activation and stress (**Fig. 3e**). To determine whether these transcriptional changes were accompanied by coordinated epigenetic remodeling, we next examined chromatin accessibility in CD14^+^ monocytes. Individuals with CD exhibited increased accessibility at regulatory regions proximal to key inflammatory and chemotactic genes, including *IL10*, *TNFRSF18*, and *CCR2* (**Extended Data Fig. 5e**, **Supplementary Table 3**). Further analysis of CD-enriched differentially accessible regions revealed significant enrichment of pathways associated with cytokine production, mononuclear cell differentiation and migration, antigen receptor–mediated signaling, type II interferon production, and monocyte chemotaxis (**Extended Data Fig. 5f**). In parallel, differential TF motif accessibility analysis demonstrated increased activity of TF central to inflammatory and stress-responsive programs, including AP-1 family members, IRFs, ATF family factors, and BHLHE40, alongside regulators of myeloid activation such as MAF and CREB1 (**Extended Data Fig. 5g**, **Supplementary Table 3**). Together, these data indicate that CD14^+^ monocytes in CD undergo coordinated transcriptional and epigenetic activation, driven by inflammatory TF networks that reinforce cytokine production, antigen presentation, and migratory capacity, thereby establishing a pro-inflammatory monocyte state in chronic intestinal inflammation.

To obtain a detailed and integrated view of dysregulated TFs and their target genes in CD14^+^ monocytes, we next analyzed differential eRegulon activity between HC and individuals with CD. CD-enriched CD14^+^ monocytes exhibited increased activity of eRegulons governed by key myeloid, inflammatory, and stress-responsive TFs, including SPI1, CEBPB, BATF3, IRFs, RELB/NFKB1, KLF family members, ATF4, and NFE2L2 (**Fig. 3f, Supplementary Table 3**). Target genes of these eRegulons were enriched for pathways central to inflammatory monocyte function, including NF-κB and cytokine-mediated signaling (BATF3, RELB), innate immune responses (KLF2, IRF1), antigen processing and presentation, and cell adhesion (VDR, JUNB), consistent with heightened inflammatory activation (**Extended Data Fig. 5h**). These findings define a CD-associated regulatory state in CD14^+^ monocytes characterized by reinforced inflammatory signaling, enhanced antigen-presenting capacity, and increased migratory potential.

Among the eRegulons enriched in CD, networks regulated by FOSL2 and NFKB1 emerged as key regulators within the expanded CD14^+^ monocyte 2/3 and IL1B^+^ CD14^+^ monocyte populations, respectively (**Fig. 3g**). FOSL2- and NFKB1-regulated eRegulons were also preferentially activated in HSC/MPP from individuals with CD (**Fig. 1i**), suggesting early establishment of inflammatory programs. To characterize conserved regulatory circuits, we compared differential eRegulon activity between HC and CD in progenitor HSC/MPP and progeny CD14^+^ monocytes. Through comparing across two distinct cell types, we detected a moderate correlation (Pearson *r* = 0.556), with several key eRegulons co-upregulated, including regulators of myeloid identity (CEBPB, SPI1), inflammatory and immune activation (NFKB1, REL, RELB, IRF1, FOSL2, BATF3, KLF13), stress and metabolic response (ATF4, ZBTB7A) (**Fig. 3h**).

We next asked whether these programs present in PBMC were also reflected in inflamed tissue. Projection of the CD-enriched HSC/MPP and CD14^+^ monocyte signature onto colonic single-cell data^7^ revealed their strong expression in intestinal monocytes from individuals with CD (**Extended Data Fig. 5i**). The shared activation signature across circulating progenitors, circulating monocytes, and tissue infiltrating monocytes, together with the expansion of intestinal monocytes in CD^6,7,54^ and reduced circulating pools (**Extended Data Fig. 1e**), may reflect a rapid flux of newly minted inflammatory monocytes into the inflamed intestine^3^. Thus, in CD, inflammatory, stress-responsive, and metabolically adaptive programs are likely imprinted in early progenitors, propagated to circulating monocytes, and paralleled by transcriptionally similar activation states in tissue-infiltrating myeloid cells.

### Core Crohn’s disease-associated molecular programs are conserved across hematopoietic lineages

Building on our findings of co-regulated eRegulons across hematopoietic compartments, including early progenitor HSC/MPP, more differentiated CLPs, and mature myeloid cells, we hypothesized that a core inflammatory, stress-responsive, and metabolically activated program may be initiated at the level of an early common progenitor. This program may drive the altered frequencies and pro-inflammatory phenotypes observed in downstream myeloid and lymphoid cells in CD. To test this, we mapped CD-specific eRegulons (defined as those with significantly increased activity in individuals with CD compared to HC) in HSC/MPP, CD14^+^ monocytes, and CLPs, revealing a core set of 43 eRegulon programs consistently upregulated across all 3 cell types (**Fig. 3i**). The shared CD-enriched eRegulons were dominated by transcription factors governing inflammatory, stress-responsive, and metabolically activated programs. Core inflammatory regulators included NFKB1, RELB, IRF1, and JUNB, interweaving with multiple concurrently upregulated stress-response and metabolic regulators (e.g., ATF4, NFE2L2). In parallel, lineage-associated TFs including CEBPB, SPI1, RUNX3, and KLFs were also consistently enriched, suggesting that metabolic, inflammatory, and stress-related states are tightly coupled to altered differentiation and effector programming (**Fig. 3i**). Collectively, these findings point to two non-exclusive models: inflammatory and stress programs may be imprinted at the progenitor stage and propagated into both myeloid and lymphoid lineages, or alternatively, convergent exposure to inflammatory cues may induce parallel reprogramming across hematopoietic compartments.

### Colitis primes hematopoietic progenitors to amplify pathogenic inflammation in mice

To distinguish between progenitor-imprinted and inflammation-driven models, and to directly test the contribution of HSPC alterations to intestinal inflammation, we employed a mouse BM chimera model of colitis-induced progenitor reprogramming to assess lineage outputs and phenotypic consequences. Mixed BM chimeras were generated by transplanting a 1:1 mixture of congenically marked BM Lineage^-^ donor cells from control (CD45.1^+^/2^+^) and DSS-treated (CD45.1^+^) mice into lethally irradiated CD45.2^+^ recipients (**Fig. 4a**). Following an 8-week reconstitution period, successful engraftment and equal contribution from both donor populations were confirmed via flow cytometry analysis of peripheral blood (**Extended Data Fig. 6a**). All recipient mice were then subjected to DSS to assess competitive, cell-intrinsic phenotypes. BM progenitor profiling by flow cytometry revealed markedly increased frequencies of GMP and ILCP, along with decreased CMP frequencies among the DSS-experienced cells (**Fig. 4b, Extended Data Fig. 6b**), consistent with shifts observed in non-chimeric DSS colitis (**Extended Data Fig. 3d**). Bias in progenitor frequencies of DSS-experienced cells was accompanied by increased frequencies of downstream myeloid progeny, including both Ly6C^low^ and Ly6C^high^ monocytes, across colitis-relevant tissues, including colon lamina propria, mesenteric lymph nodes (mLN), and spleen (**Fig. 4c, Extended Data Fig. 6c-d**). Low ILC frequencies in mixed chimeras precluded robust donor analysis, but prior reports of ILC expansion in murine colitis suggest ILCP skewing may also alter tissue pools^55,56^. To further characterize the intrinsic alterations induced by colitis and conferred from progenitors to the myeloid compartment, we differentiated BM progenitor cells from control and DSS-treated mice into macrophages *in vitro*, generating bone marrow-derived macrophages (BMDMs) (**Fig. 4d**). RNA-Seq revealed that BMDMs generated from DSS-experienced progenitors (“DSS BMDMs”) acquired distinct transcriptional profiles, marked by a baseline activated and migratory state (**Extended Data Fig. 6e-f**). GO enrichment analysis of upregulated genes in DSS BMDMs highlighted significant enrichment in pathways, such as innate immune response (e.g., *Mx2, Ifit1, Oas1a*, *Nlrc5*), cytokine-mediated signaling pathway (e.g., *Stat1, Stat2, Irf1*), NF-κB signaling pathway (e.g., *Ikbke*, *Pml*), cell adhesion (e.g., *Bst2, Itgb7*), and myeloid cell differentiation (e.g., *Il12rb1*) (**Fig. 4d, Extended Data Fig. 6f, Supplementary Table 4**).

**Figure 4:**
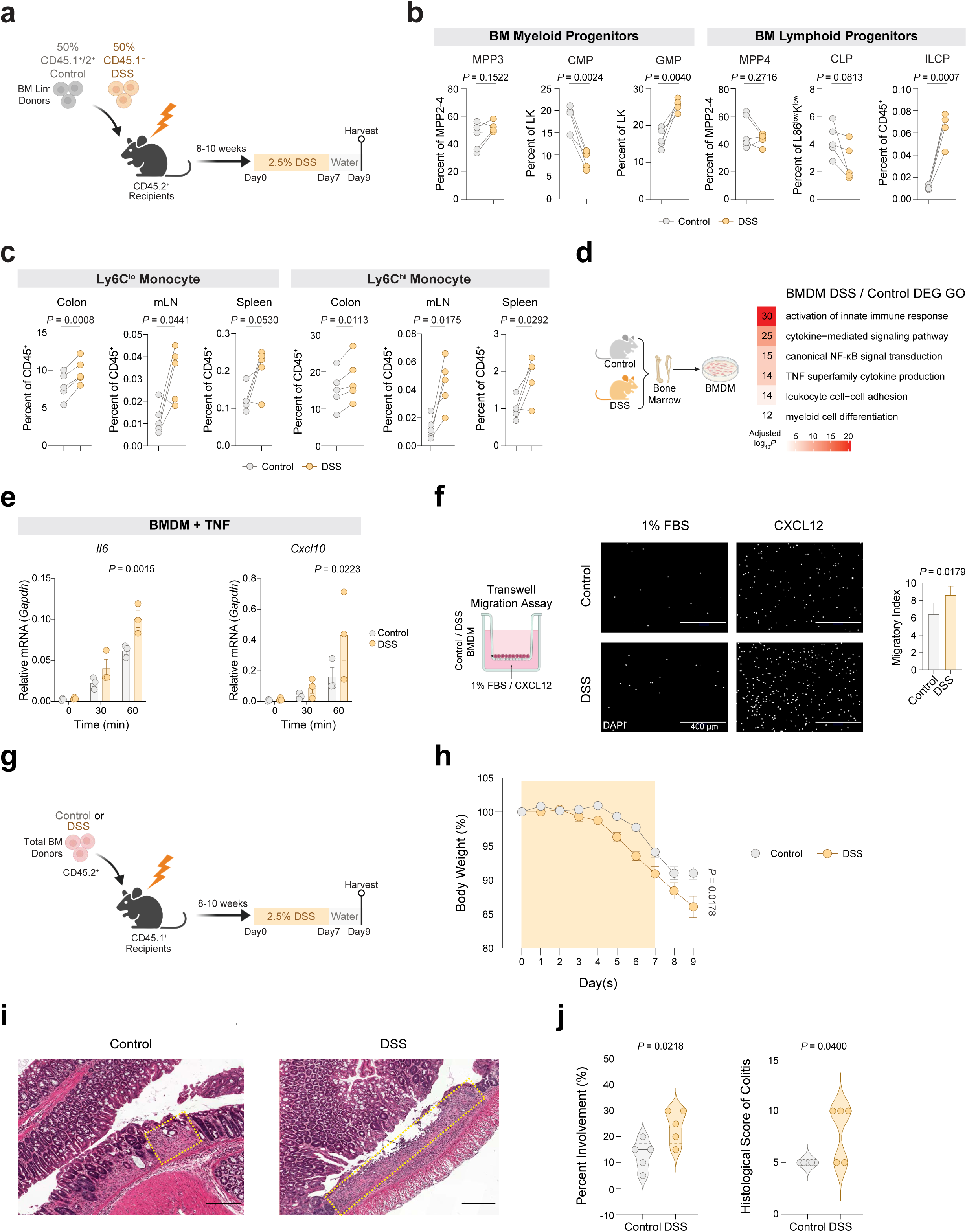
Colitis primes hematopoietic progenitors to amplify pathogenic inflammation. (a): Schematic of mixed bone marrow chimera generation using a 1:1 mixture of BM Lineage^-^ donor cells from control (CD45.1^+^/2^+^) and DSS-treated (CD45.1^+^) mice, transplanted into lethally irradiated naïve recipients (CD45.2^+^). *n* = 4-5 mice per donor group, *n* = 10 recipients. (b-c): Relative frequencies of indicated BM HSPC subsets (b) and Ly6C^lo^ and Ly6C^hi^ monocytes in colon, mLN, and spleen (c), within the corresponding congenic compartments of chimeras described in (a). *n* = 5 recipient mice. Representative of two independent experiments. (d): Schematic of BMDM generation from control and DSS-experienced mice (left). Enrichr GO terms for genes significantly upregulated in BMDMs generated from DSS-treated mice compared to controls (right), curated and ranked by adjusted *P* values. *n* = 3 mice per group. (e): Expression of *Il6* and *Cxcl10* relative to *Gapdh* in control and DSS-experienced BMDMs following TNF stimulation. *n* = 3 mice per group. Representative of two independent experiments. (f): Schematic overview of BMDM transwell migration assay (left). Representative DAPI-stained images of migrated BMDMs after 8 hours with 1% FBS or 100 ng/ml CXCL12 (middle). Migratory index (right) calculated as the fold change in the number of migrated BMDMs with CXCL12 versus 1% FBS. *n* = 5 mice per group. Scale bars, 400 μm. Representative of two independent experiments. (g): Schematic of bone marrow chimera generation using bulk BM donor cells (CD45.2^+^) from control or DSS-treated mice, transplanted into lethally irradiated naïve recipients (CD45.1^+^). *n* = 5 mice per donor group, *n* = 9-10 mice per recipient group. (h): Change in body weight relative to baseline (day 0) of chimeric mice described in (g). (i): Representative H&E-stained colon sections from chimeras receiving BM donor cells from control (left) or DSS-treated (right) mice, collected on day 9 following the DSS challenge. Dashed boxes highlight areas of crypt destruction. Scale bars, 200 μm. (j): Percent of tissue involvement and histological scores of colitis from colon sections of chimeras described in (g). *n* = 5 mice per group. (b/c): Two-tailed paired *t*-tests; (d): one-sided hypergeometric test, adjusted by Benjamini-Hochberg FDR procedure; (e/h): two-way ANOVA with Tukey multiple comparisons test; (f/j): two-tailed unpaired *t*-tests. Data are shown as mean ± s.e.m. (e/f/h) or median ± first and third quartiles with individual data points (j).

To explore the link between epigenetic priming in progenitors and transcriptional output in differentiated cells, we intersected genes with increased chromatin accessibility in BM HSC/MPP from DSS-treated mice with genes upregulated in DSS BMDMs relative to controls. These included genes involved in innate sensing and inflammatory signaling (*Nod1, Nlrc5, Gbp5, Ikbke, Tnfsf8, Jak2, Csf3r),* myeloid activation and immunoreceptor signaling (*Fcgr4, Siglec1, Pde7b),* and phagocytosis and lysosomal effector function (*Ctsh, Plekhm1*) (**Extended Data Fig. 6g**). These findings suggest that DSS-induced epigenetic programming of myeloid progenitors drives the generation of macrophage progeny with enhanced inflammatory potential.

To determine the functional consequences of these progenitor primed programs in macrophages, control and DSS BMDMs were stimulated with TNF, a key inflammatory cytokine elevated in both the BM niche and colon during colitis (**Fig. 2b**). DSS BMDMs showed significantly higher expression of key mediators of intestinal inflammation, *Il6* and *Cxcl10*^57,58^, compared to controls (**Fig. 4e**). In addition, transwell assays revealed increased migration of DSS BMDMs toward CXCL12, a stromal chemokine that directs macrophage trafficking into inflamed tissues^59^ (**Fig. 4f**, **Extended Data Fig. 6h**). Taken together, these results indicate that colitis-induced reprogramming in progenitors enhances the proinflammatory and migratory capacity of their macrophage progeny.

To assess whether colitis-induced alterations in lymphopoiesis and myelopoiesis directly contribute to the exacerbation of colitis, we generated BM chimera by transplanting BM cells from either control or DSS-treated CD45.2^+^ donor mice to lethally irradiated CD45.1^+^ recipients (**Fig. 4g**). All recipient mice were challenged with DSS after 8 weeks of reconstitution. Recipient mice that received BM from DSS-treated donors exhibited exacerbated colitis, as indicated by more pronounced weight loss compared to recipients of control BM (**Fig. 4h**). Histological analysis revealed more extensive crypt destruction and ulceration in colons of these mice (**Fig. 4i**), and pathology scoring confirmed significantly greater tissue involvement and more severe colonic inflammation (**Fig. 4j**, **Supplementary Table 5**). In conclusion, these findings suggest that colitis induces durable epigenetic programs in hematopoietic progenitors, which convey proinflammatory phenotypes to progeny immune cells to directly exacerbate colitis, supporting a progenitor-intrinsic mechanism of inflammatory pathogenesis.

### Inflammatory cytokines recapitulate Crohn’s disease-associated HSPC programs

As colitis induces durable, pathogenic hematopoietic progenitor programs in mice that overlap with TNF-responsive transcriptional signatures (**Extended Data Fig. 4g**), and given that effective therapies for IBD largely target inflammatory cytokines, we next examined whether HSPCs from individuals with CD exhibit analogous cytokine-associated transcriptional signatures. To address this, we intersected CD-enriched genes with previously defined TNF- and IL-6-responsive gene programs in human HSPCs^60,61^. A substantial fraction of CD-associated genes overlapped with cytokine-induced signatures (**Fig. 5a**), indicating that inflammatory cytokines capture a core component of the chronic intestinal inflammation-associated progenitor program. Interestingly, shared CD and TNF-upregulated genes were enriched for pathways related to protein translation and peptide biosynthesis, OXPHOS, and apoptotic signaling (**Fig. 5b**). Of note, antigen presentation pathways were also upregulated in IL-6-treated HSPCs, suggesting convergence of multiple inflammatory cytokines on common progenitor activation programs. Collectively, these observations indicate that inflammatory cytokines, particularly TNF, are associated with a metabolically and biosynthetically activated progenitor program that characterizes CD-associated HSPCs.

**Figure 5:**
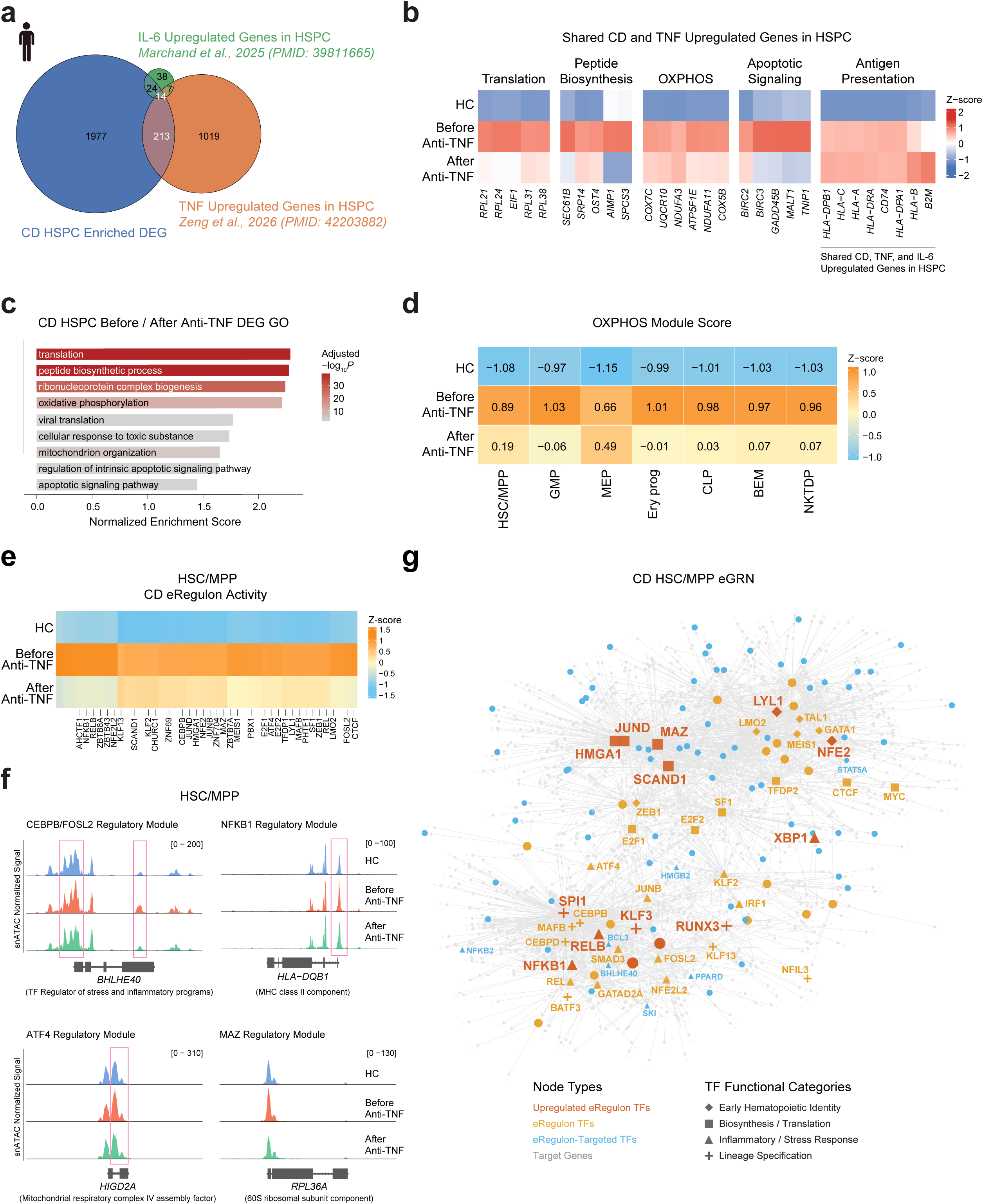
Inflammatory cytokines induce Crohn’s disease–associated HSPC programs that are attenuated by anti-TNF therapy. (a): Venn diagram illustrates overlap between CD-enriched DEGs and previously reported IL-6- and TNF-upregulated gene signatures in human HSPCs^60,61^. (b): Heatmap of z-scored mean expression of genes shared between CD- and TNF-upregulated HSPC programs in (a) across HC, CD before anti-TNF treatment, and CD after anti-TNF therapy. Genes are grouped by biological functions. (c): Selected GO terms enriched among DEGs between pre- and post-anti-TNF HSPCs, ranked by normalized enrichment scores. The analysis includes only CD-enriched DEGs (CD vs. HC; log_2_FC > 0, FDR < 0.05) that are modulated by TNF blockade (before vs. after anti-TNF; log_2_FC > 0, FDR < 0.05). (d): Heatmap of OXPHOS module scores across HSPC subsets in HC and in individuals with CD before and after anti-TNF treatment. (e): Heatmap of eRegulon activity in HSC/MPP across HC, CD before anti-TNF, and CD after anti-TNF therapy, restricted to eRegulons significantly upregulated in CD prior to treatment compared with HC (log_2_FC > 0, adjusted *P* < 0.01) and significantly reduced following anti-TNF treatment (before vs. after anti-TNF; log_2_FC > 0, adjusted *P* < 0.01). (f): Genome browser tracks of ATAC-Seq signals at *BHLHE40*, *HLA-DQB1*, *HIGD2A*, *and RPL36A* within +/+ eRegulons in HSC/MPP from HC, CD before anti-TNF, and CD after anti-TNF. (g): Enhancer-driven gene regulatory network (eGRN) of CD-enriched HSC/MPP. Upregulated eRegulon TFs (orange) denote TFs that both drive CD-associated eRegulons and exhibit increased expression in CD comparing to HC, whereas eRegulon TFs (yellow) denote TFs that define CD eRegulons independent of expression change. eRegulon-targeted TFs (blue) represent CD eRegulons target genes that encode TFs, and target genes (gray) denote downstream non-TF targets. TFs with multifunctional roles are annotated according to their well-established primary functions in hematopoietic progenitors. (a/b/g): pseudo-bulk DEG analysis by edgeR (log_2_FC > 0, FDR < 0.05, Benjamini–Hochberg correction); (c): permutation test, adjusted by Benjamini–Hochberg correction procedure; (e/g): two-sided Wilcoxon rank-sum test with Bonferroni correction (eRegulon activity).

### Anti-TNF therapy normalizes altered HSPC phenotypes in Crohn’s disease

To determine whether these cytokine-associated progenitor programs are reversible, we leveraged our prospective longitudinal cohort with paired pre- and post-treatment samples from individuals receiving anti-TNF therapy. Following treatment, progenitor populations that were reduced in CD showed partial restoration, most notably MEP and CLPa populations, which increased toward healthy control levels (**Extended Data Fig. 7a**).

At the transcriptional level, anti-TNF therapy broadly attenuated HSPC programs shared between CD and TNF stimulation, with prominent effects on translation-, metabolic-, and stress-associated pathways (**Fig. 5c**). In particular, genes elevated in untreated CD progenitors, including those involved in inflammatory signaling (*SOCS3*, *PIM1*, *BCL3*, *FOSL2*, *IL18*), translation (*RPL21*, *RPL24*, *EIF1*), peptide biosynthesis (*SRP14*, *AIMP1*), mitochondrial metabolism and OXPHOS (*COX7C*, *NDUFA3*, *ATP5F1E*), and cellular stress and apoptotic signaling (*BHLHE40*, *GADD45B*), were markedly reduced after anti-TNF therapy (**Fig. 5b-c**, **Extended Data Fig. 7b**, **Supplementary Table 6**). In contrast, genes involved in antigen presentation remained largely unchanged after therapy (**Fig. 5b**), consistent with compensatory activation through IL-6-dependent signaling pathways.

Given the prominence of metabolic pathways within TNF-associated progenitor programs, we next examined mitochondrial respiration in greater detail. OXPHOS genes elevated in untreated CD, including multiple subunits of the mitochondrial respiratory chain and ATP synthase (e.g., *NDUFS5*, *UQCRB*, *COX6B1*, *ATP5ME*, *CYCS*), were consistently reduced following anti-TNF therapy (**Extended Data Fig. 7c**). Module scoring further confirmed that TNF blockade attenuated mitochondrial overactivation and excessive OXPHOS activity across progenitor populations in CD (**Fig. 5d**).

Following evidence that anti-TNF therapy reshapes HSPC composition and metabolic activity, we next focused on early progenitor populations, particularly HSC/MPP, to determine how treatment impacts the core regulatory networks (eRegulons) that govern stem and progenitor function. CD-enriched HSC/MPP eRegulons spanning inflammatory, stress-responsive, and biosynthetic programs, including modules centered on NF-κB family members (NFKB1/RELB), CEBPB, JUNB, FOSL2, biosynthetic and chromatin regulators (MAZ, HMGA1, SCAND1, JUND), and stress-adaptation factors (ATF4, NFE2L2), were uniformly attenuated after treatment (**Fig. 5e, Supplementary Table 1**). Furthermore, *BHLHE40*, a key node within the CEBPB/FOSL2 regulatory modules and a conserved inflammatory stress gene shared across mouse DSS colitis, acute TNF stimulation, and human CD HSC/MPP, showed reduced chromatin accessibility after treatment (**Fig. 5f**). In parallel, chromatin accessibility at the NFKB1-*HLA-DQB1*, ATF4–*HIGD2A*, and MAZ–*RPL36A* regulatory modules, each elevated in CD, was also dampened after therapy. Overall, these results indicate that anti-TNF therapy selectively attenuates cytokine-associated inflammatory, stress-responsive, and biosynthetic regulatory programs in CD HSC/MPP.

Finally, in light of previous studies describing TF regulatory circuits underlying hematopoietic stem cell reprogramming^62^, we constructed a CD-specific HSC/MPP eRegulon network (eGRN) that summarizes the core regulatory architecture of pathogenic progenitor reprogramming in Crohn’s disease. This analysis revealed a coordinated HSC/MPP regulatory landscape organized into interconnected functional modules, centered on inflammatory signaling (NF-κB-centered modules), stress and immune activation (ATF4- and NFE2L2-associated programs), lineage priming (SPI1/CEBPB- and RUNX3-linked circuits), and biosynthetic/translation-associated regulation (including MAZ- and HMGA1-associated modules) (**Fig. 5g**). Early hematopoietic identity modules (LYL1, MEIS1) remained embedded within the network, indicating preservation of progenitor identity alongside inflammatory and metabolic rewiring. Notably, many of the central hubs within this network correspond to transcriptional programs induced by inflammatory cytokines, including TNF, supporting a close association between cytokine exposure and coordinated metabolic and lineage-regulatory rewiring in early progenitors.

## Discussion

Inflammation is known to alter hematopoietic stem cells^13–15,17^, but the contribution of altered hematopoiesis to the pathogenesis of chronic inflammatory disease, and the underlying cellular and molecular mechanisms, have remained elusive. Progress has been hampered by the difficulty of prospectively analyzing hematopoietic progenitor cells from the bone marrow in humans in the context of active disease and treatment. Insights from experimental colitis models have suggested that inflammatory cytokines and microbial translocation can remodel BM niches and bias hematopoietic output^37–39,63,64^, yet direct evidence of alterations in hematopoiesis in human IBD has been lacking. Through deep transcriptomic and epigenomic characterization of cHSPCs, we overcame these limitations to directly study altered hematopoiesis and immune progenitors in CD. Our analyses provide the first demonstration that HSPCs are extensively reprogrammed in CD, highlighting disease-associated progenitor states and implicating inflammatory hematopoiesis as potential drivers of pathogenic immune function.

These findings support a model in which reprogrammed progenitors reshape downstream immune compartments, rather than simply reflecting intestinal inflammation. Although we cannot exclude the contribution of parallel regulatory circuits established across multiple hematopoietic lineages, our data suggest that altered HSPC phenotypes confer dysfunctional states to mature immune cells, thereby contributing to systemic inflammation and tissue pathology. In the myeloid lineage, CD14^+^ monocytes segregated into transcriptionally distinct clusters, including IL1B^+^ inflammatory subsets enriched for NF-κB- and cytokine-driven programs. These resemble tissue monocyte/macrophage states described in previous single-cell studies, which have been linked to IBD disease severity and therapeutic response^3–7^. The overlap between progenitor-level gene regulatory networks (eGRNs) and signatures of inflammatory CD14^+^ monocytes suggests that pathogenic myeloid phenotypes are at least partly epigenetically encoded in progenitors and conferred through differentiation.

Beyond myelopoiesis, our data reveal a substantial lymphoid component to progenitor reprogramming in CD. In individuals with CD, we observed expansion of a transcriptionally distinct CLP subset (CLPc) that shares biosynthetic, metabolic, and regulatory features with the expanded HSC/MPPb population. CLPc exhibited highly concordant eRegulon activity with HSC/MPP, indicating that inflammatory and metabolic programs established early in hematopoiesis are preserved during lymphoid commitment. These findings suggest that cytokine-driven progenitor activation in CD extends into the lymphoid lineage and may prime downstream innate-like lymphoid differentiation. Although we observed robust ILCP expansion in murine colitis, ILCPs were not directly detected in the human dataset, as these populations are largely CD34⁻ in circulation^65,66^ and therefore fall outside the scope of PIE-Seq-based enrichment. As a result, our analyses capture lymphoid rewiring at the CLP stage but do not address whether these programs extend into more differentiated lymphoid progenitors, including ILCPs. This limitation is notable in light of prior studies showing that circulating human ILCs and ILCPs are altered in CD, with evidence of increased activation and redistribution of ILC precursors during intestinal inflammation^67–69^. Future work directly profiling human ILCPs and mature ILCs will be required to determine whether the cytokine-driven regulatory programs identified in HSC/MPP and CLPs extend into these more differentiated compartments and how such progenitor reprogramming contributes to remodeling of intestinal ILC populations in CD.

Mechanistically, our analyses implicate inflammatory cytokines as major contributors to progenitor reprogramming, with TNF-responsive transcriptional and regulatory programs comprising a substantial component of altered HSPC programs in CD. In both human CD and murine colitis, disease-associated progenitor programs overlapped with TNF-responsive gene signatures spanning inflammatory signaling, metabolic activation, and loss of quiescence, but this overlap was incomplete, indicating that TNF alone does not account for the full spectrum of CD-associated reprogramming. IL-6-responsive programs also intersected with CD-enriched progenitor signatures, particularly in pathways related to antigen presentation and stress/metabolic adaptation, yet likewise failed to recapitulate the complete disease-associated program. Additional inflammatory axes, including IL-12/23 signaling^1^, which are central to CD pathogenesis and effective therapeutic targets, may further shape progenitor phenotypes but remain largely unexplored. Moreover, despite the identification of hundreds of genetic variants associated with CD^70,71^, their mechanistic links to HSPC regulation have been difficult to define, in part due to limited access to human BM biopsies. Recently, *TNFSF15*, a leading CD-associated locus^71^, was shown to be linked to increased granulopoiesis and elevated circulating neutrophil abundance in human IBD^39^. Defining how individual genetic variants and combinatorial cytokine cues remodel HSPC transcriptional, epigenetic, and metabolic programs will be critical for understanding altered hematopoiesis in CD and other inflammatory conditions, and for predicting how immunomodulatory therapies reset upstream immune regulation.

Overall, our findings position hematopoietic progenitors as important upstream regulators and potential therapeutic entry points for immune dysregulation in CD. A limitation of this work is that we relied on in-depth analysis of circulating HSPCs as surrogates for BM progenitors; although validated in prior work^17–21^, this approach may not fully capture the complexity of BM-resident niches or their direct links to tissue myeloid and lymphoid populations. Future studies should clarify specific stromal mechanisms, cytokines, and microbial signals that jointly sculpt the BM niche and how biased progenitor pools translate into altered intestinal immune cell ecosystems in CD. Given the involvement of progenitor TF and gene programs in CD and their prominent influence on immune status, HSPC biomarkers could hold promise for guiding existing therapies. Moreover, because of their potential for self-renewal and to convey inherited pathogenic programs to mature immune cells, dysregulated HSPCs represent appealing cellular targets of future therapies at the root of immune dysfunction in CD, and potentially other inflammatory conditions.

## Methods

### Study Cohort

Study participants with Crohn’s disease (CD) and other forms of intestinal inflammation were recruited at Weill Cornell Medicine (WCM; New York, NY, USA). The participants in the CD cohort met diagnostic criteria for CD, and clinical disease activity was assessed using the Harvey–Bradshaw index (HBI). PBMC samples were collected under protocols approved by the Institutional Review Boards of WCM (IRB #18-06019340 and #19-11021081), and written informed consent was obtained from all study participants. Seven healthy controls were recruited through AllCells (Alameda, CA, USA). Demographic and clinical characteristics of both healthy controls and participants with CD are summarized in **Extended Data Table 1**.

### Progenitor input enrichment sequencing

Cryopreserved PBMCs from 6–8 donors were thawed in a 37°C water bath and transferred into 15 mL conical tubes containing 10 mL of thawing medium (RPMI supplemented with 10% FBS at room temperature) per batch. After mixing by gentle inversion, 10–15% of cells from each sample were set aside for live PBMC sorting. All samples were centrifuged at 350 × g for 10 min at 21°C. The reserved 10–15% aliquots were resuspended in MACS buffer (1× PBS supplemented with 2 mM EDTA and 0.5% BSA) and kept on ice. The remaining cells from all donors were pooled into a single tube and enriched for CD34^+^ cells using the CD34 MicroBead Kit (Miltenyi #130-046-702) and MS Columns (Miltenyi #130-042-201). Pooled cells were stained at 4°C for 30 min with antibodies against lineage markers (1:25, BV510, BioLegend #348807) and CD34 (1:100, FITC, Miltenyi #130-113-178) in the dark. After a wash with MACS buffer, live pooled lineage⁻ CD34^+^ (Lin^-^ CD34^+^) cells and individual PBMCs were resuspended in 7-AAD Viability Staining Solution (1:100, BioLegend #420404). Without an additional wash step, Lin⁻ CD34^+^ cells were sorted directly into an individual PCR tube via a FACSAria™ Fusion Flow Cytometer (BD Biosciences), followed by equal sorting of live PBMCs from the reserved aliquots into the same tube, maintaining a final PBMC:Lin^-^ CD34^+^ cell ratio between 7:1 and 4:1. Nuclei were isolated using the low-input protocol from 10x Genomics (CG000365 | Rev C). Multiomic libraries were prepared targeting the recovery of 8,000–15,000 nuclei per sample lane, using the Chromium Next GEM Single Cell Multiome ATAC + Gene Expression Reagent Bundle (10x Genomics #1000283) and the Chromium Next GEM Chip J Single Cell Kit (10x Genomics #1000234), according to the manufacturer’s user guide (10x Genomics, CG000338 | Rev F). Libraries were quantified with the Qubit™ dsDNA Quantification Assay Kit (Thermo Fisher Invitrogen #Q32854) on a Qubit 3 Fluorometer (Thermo Fisher Invitrogen) and with the High Sensitivity DNA Kit (Agilent #4067-4626) on a 2100 Bioanalyzer (Agilent). Sequencing was performed on an Illumina NovaSeq X Plus or NovaSeq 6000 platform by the Genomics Resources Core Facility (GRCF) at WCM and data were processed using Cell Ranger ARC (v2.0.1).

### Genotype-based demultiplexing

Low-pass whole-genome sequencing (∼3 Gb, ∼1× coverage) was performed on 0.2-1 × 10⁶ PBMCs from each donor by Genewiz from Azenta Life Sciences (South Plainfield, NJ, USA). Sequencing reads were trimmed using TrimGalore! and aligned to the human reference genome (hg38) using bwa-mem2. Reads with low mapping quality were filtered, and duplicates were marked and removed using Picard MarkDuplicates. Variant calling was performed with bcftools on both original and downsampled BAM files, followed by normalization and filtering to generate variant call format (VCF) files. snRNA-Seq BAM files generated by Cell Ranger ARC were used in conjunction with the merged VCF files from the corresponding donors within each multiomic library for demultiplexing. The Demuxafy framework^73^ was employed to execute Souporcell^74^, using the snRNA-Seq BAM and the merged VCFs as inputs to cluster cells and assign donor identities based on the concordance between single-cell and WGS-derived variants.

### Gene expression data processing

The filtered feature-barcode matrices from the Cell Ranger output of each library were used to generate individual Seurat objects. A rigorous quality control (QC) and filtering pipeline was applied to each object: First, doublets and cells unassigned to any sample, as identified by Souporcell, were removed. Standard QC metrics were then applied to filter out cells with outlier RNA counts and features, high mitochondrial gene content, low ATAC-Seq fragment counts, a low fraction of reads in peaks, and low TSS enrichment scores. Following this initial filtering, doublet scores for the remaining cells were calculated using Scrublet^75^. The data for each library were normalized, scaled, and subjected to dimensionality reduction and clustering to identify and remove clusters exhibiting poor QC metrics. After comprehensive filtering, the individual Seurat objects were merged into a single object. This integrated dataset was re-processed through standard normalization and scaling steps, including log-normalization of gene expression values followed by scaling across cells prior to dimensionality reduction. Finally, PCA was performed, followed by UMAP for visualization and graph-based clustering. Potential batch effects were evaluated in the post-filtered PBMC-PIE dataset by examining PCA and UMAP embeddings colored by library, batch, and donor identity across major cell types. No systematic batch-driven separation or distortion of cell-type structure was observed in global embeddings or clustering, including within HSPC populations. Therefore, batch correction was not applied for global cell-type identification or downstream analyses of the full dataset. In contrast, within the myeloid compartment, batch-associated structure was observed, with certain clusters enriched for specific libraries. To mitigate these effects, myeloid cells were subsetted and batch correction was performed using Harmony prior to subclustering, and Harmony-corrected embeddings were used exclusively for myeloid-specific analyses.

### Single-nucleus ATAC-Seq data preprocessing

The chromatin accessibility component of the single-nucleus multiome dataset was processed and analyzed using the R package Signac^76^ (v1.9.0). To ensure consistency across data modalities, cellular barcodes were filtered based on the gene expression QC metrics established in Seurat; no additional cell filtering was performed on the ATAC-Seq data. Accessible chromatin regions were identified by performing peak calling independently for each experimental batch using MACS2. Peaks located on non-standard chromosomes or within genomic blacklist regions (hg38) were removed. A unified consensus peak set was created by merging peak sets from all batches using GenomicRanges::reduce, retaining only peaks with widths between 20 and 10,000 bp. A feature-by-cell count matrix was then generated based on this consensus set and EnsDb.Hsapiens.v86 annotations. Finally, the individual objects were merged into a single comprehensive Seurat object, normalized using term frequency-inverse document frequency (TF-IDF), and subjected to singular value decomposition (SVD) for downstream analysis.

### Cell type annotation

Following quality control and filtering, cell type annotation was performed using a multi-resolution clustering strategy. Cells were clustered in Seurat by building a shared nearest neighbor (SNN) graph based on PCA embeddings (or Harmony embeddings for subset analyses) and identifying communities using the Louvain algorithm. To capture both broad lineages and fine-grained substates, unsupervised clustering was performed across multiple resolutions (e.g., 0.2, 0.4, 0.8) using Harmony-integrated embeddings. Clusters were assigned to cell types based on the expression of canonical marker genes visualized via feature plots (e.g., *CD3D* for T cells, *VCAN* for monocytes, *MEIS1* for HSPCs), together with cluster-specific marker genes identified using the FindAllMarkers function with the Wilcoxon rank-sum test. A hierarchical annotation approach was applied, whereby lower-resolution clusters were used to define major cell lineages and higher-resolution clusters were leveraged to resolve more granular subtypes. For lineage-specific refinement, HSPCs and myeloid cells were subset and reprocessed (normalization, PCA/UMAP, neighbors/clustering). Within the myeloid compartment, Harmony integration was performed on PCs 1:20 using orig.ident as the batch variable, and the resulting Harmony embeddings were used for both clustering and MiloR neighborhood construction. High-resolution clustering enabled further stratification of the HSC/MPP compartment into HSC/MPPa and HSC/MPPb, the CLP compartment into CLPa, CLPb, and CLPc, and to distinguish CD14^+^ monocyte subsets. To ensure accurate annotation of the heterogeneous HSPC compartment, the dataset was cross-referenced with multiple published studies^17,21,22^.

### MiloR differential abundance analysis

Differential abundance analysis was performed using the MiloR package^25^ to identify subtle shifts in cell state density across the transcriptional manifold. A k-nearest neighbor (KNN) graph was constructed based on low-dimensional embeddings (PCA for HSPCs and Harmony embeddings for myeloid cells) with k = 10 and d = 30. Cell neighborhoods were defined using prop = 0.1, k = 10, and d = 30. For each neighborhood, cell counts from individual samples were quantified, and differential abundance between cohorts was tested using a negative binomial generalized linear model. *P*-values were corrected for multiple testing using the graph-based spatial FDR weighting method.

### Transcription factor activity analysis

Transcription factor (TF) activity was inferred from chromatin accessibility data using the Signac package. Consensus peak regions defined during ATAC-Seq preprocessing were annotated with TF binding motifs from the JASPAR2020 database (Homo sapiens)^77^. Bias-corrected chromatin accessibility deviation Z-scores were computed for each cell and motif using the chromVAR framework implemented in the RunChromVAR function. Differential TF activity between groups was assessed using the Wilcoxon rank-sum test via the FindMarkers function in Seurat.

### Enhancer-based gene regulatory network inference

Enhancer-based gene regulatory networks (eGRNs) were constructed using the SCENIC+ (v1.0.0) pipeline^32^, which integrates single-nucleus gene expression and chromatin accessibility data. Analyses were restricted to cells that passed initial quality control. For the gene expression modality, the scRNA-Seq count matrix was processed using Scanpy. Raw counts were retained, normalized to 10,000 counts per cell, log-transformed, scaled, and used to identify highly variable genes. In parallel, the scATAC-Seq data were processed using the pycisTopic pipeline to define a set of consensus accessible peak regions and generate a binary cell-by-region matrix. To facilitate motif analysis, a custom cisTarget database was generated by scoring consensus peak regions for motif enrichment using Cluster-Buster with the cis-BP motif collection. Core eRegulon inference was orchestrated using the Snakemake pipeline provided by SCENIC+. This workflow first linked putative regulatory regions to target genes based on genomic proximity, then identified TF-target gene co-expression modules from the RNA data using a gradient boosting model. In a final step, chromatin accessibility data were used to refine these modules by keeping only TF-target interactions supported by regulatory regions that were accessible and contained the relevant motifs. This integration yielded high-confidence eRegulons, defined as triplets of a TF, its bound regulatory regions, and target genes. eRegulon activity was summarized at the single-cell level using the AUCell algorithm, and the resulting per-cell eRegulon activity matrix was incorporated into the main Seurat object as an additional assay.

eRegulons significantly upregulated (adjusted *P* < 0.01, log_2_FC > 0) were intersected with genes upregulated by pseudo-bulk differential expression analysis (adjusted *P* < 0.05, log_2_FC > 0) to construct a CD-specific TF–gene regulatory network in CD HSC/MPP. TF–target relationships were retained to build a directed network, with nodes classified as upregulated eRegulon TFs, eRegulon TFs, eRegulon-targeted TFs, or target genes, as defined in **Fig. 5g**. Network visualization was performed using ggraph with a force-directed layout.

### Differential feature analysis

Differential features between groups of interest were identified using statistical approaches tailored to each data modality and cell abundance. For differential gene expression (DGE) analysis, a strategy dependent on cell count sufficiency was applied. For cell types with robust representation (≥20 cells per sample and ≥2 samples per group), a pseudo-bulk DGE analysis was performed by aggregating single-cell counts to the sample level and applying edgeR^78^ via the muscat package. For cell types with fewer cells, for which pseudo-bulk aggregation was not feasible, a single-cell level approach using Seurat’s FindMarkers function with the MAST test (test.use = “MAST”) was used to account for zero inflation in sparse data. For differential chromatin accessibility and regulatory analyses, including both differentially accessible peaks (DAPs) and inferred eRegulon/chromVAR activity scores, non-parametric Wilcoxon rank-sum tests were applied using the FindMarkers function (test.use = “wilcox”). To prioritize high-confidence regulatory interactions, differential eRegulon analyses were restricted to enhancer–target (+/+) eRegulons supported by both increased chromatin accessibility and target gene expression. To biologically interpret the DAPs, peaks were annotated to their nearest genes using the ChIPseeker R package, associating each peak with the nearest transcriptional start site or genomic feature.

### Gene ontology and pathway enrichment analysis

Functional enrichment analyses were performed using the clusterProfiler R package. Over-representation analysis was applied to identify Gene Ontology (GO) biological processes significantly enriched (FDR < 0.01 or 0.05, as specified) among differentially expressed genes, cell type marker genes, differentially accessible regions, and eRegulon target genes. In addition, gene set enrichment analysis (GSEA) was conducted on ranked differential expression lists to assess enrichment of GO terms and Hallmark gene sets from the Molecular Signatures Database (MSigDB).

### Module score analysis

To assess the coordinated activity of predefined sets of gene lists, module scores were calculated on a per-cell basis using the AddModuleScore function in Seurat. The function calculates an average expression level of a given feature set, adjusted by subtracting the aggregated expression of a control feature set. The resulting module scores provide a single metric representing the activity of a specific biological process or pathway within each cell, and were used for both visualization and quantitative comparisons.

### Public data integration and cytokine signature comparison

A count matrix and associated metadata were obtained from a previously published study of gut biopsies from healthy controls and individuals with CD^7^ (Zenodo: 10.5281/zenodo.13768607). Following standard log normalization, these data were used to generate a Seurat object. No additional batch correction was applied to the dataset. For consistency, cell type annotations from the original study were retained. All samples from the large intestine (ascending, descending, sigmoid colon, and rectum) were consolidated into a single “colon” category. To cross-validate key cellular signatures, a bidirectional projection analysis was performed. Gene signatures identified in the current study were projected onto the Thomas et al. dataset, and reciprocally, published signatures from Thomas et al. were projected onto the dataset in this study using Seurat’s AddModuleScore function.

Transcriptional signatures of CD-associated HSPCs were compared with cytokine-stimulated progenitor signatures derived from public datasets, including differential gene expression profiles of HSPCs exposed to TNF^61^ (GEO accession: GSE249479) or IL-6^60^ (EGA accession: EGAD50000000659). Similarity between CD-associated programs and cytokine-induced signatures in HSPCs was assessed by identifying and quantifying significant overlaps between upregulated genes (log_2_FC > 0, FDR < 0.05) from CD and each cytokine-treated condition, with overlaps visualized using Venn diagrams.

### Mice

Wild-type C57BL/6J (Strain #: 000664) and B6.SJL-*Ptprc*^a^ *Pepc^b^*/BoyJ (B6 CD45.1; Strain #: 002014) mice were purchased from The Jackson Laboratory. CD45.1/2 heterozygous mice were generated by crossing these two strains. Male mice at 7-9 weeks old were used for all experiments unless otherwise noted. Mouse strains were bred and housed at the Research Animal Resource Centers of Memorial Sloan Kettering Cancer Center (MSKCC) and Weill Cornell Medicine (WCM) under specific pathogen-free conditions. All animal studies were approved by and performed according to the Institutional Animal Care and Use Committee guidelines at MSKCC (protocol number: 23-10-011) and WCM (protocol number: 2017-0031).

### Mouse DSS-induced colitis model

Male mice at 7-9 weeks old were treated with 2.5% dextran sulfate sodium (DSS; MPI #0216011090) in the drinking water or left untread (control) for 7 days, from day 0 to day 7, with water changed every other day. Control and DSS-treated mice were age- and vivarium-matched and maintained on standard chow throughout the experiment. For bone marrow chimera experiments, mice were treated with DSS for 7 days as described above, followed by 2 days of regular water before sacrifice on day 9.

### Bone marrow serum and colon homogenate cytokine measurement

For bone marrow serum collection, 21-gauge needles were used to pierce through the bottoms of 0.5 mL microcentrifuge tubes. Femora and tibiae were harvested, thoroughly dried, and cut open at one epiphysis before placing into the prepared 0.5 mL microcentrifuge tubes. These tubes were then nested inside 1.5 mL microcentrifuge tubes and centrifuged at 8,000 × g for 5 s with the lids of the outer tubes open. After centrifugation, the pelleted bone marrow cells were resuspended in 100 µL of ice-cold RPMI and subsequently centrifuged at 500 × g for 5 min at 4°C. The supernatants were collected and stored at -80°C until the day of the assay.

For colon cytokine analysis, entire colons were harvested post-sacrifice, carefully cleaned, and flushed with ice-cold PBS. Tissues were opened longitudinally, kept on ice, and residual fluid was carefully removed. Processed colons were diced into small pieces and weighed, followed by transferring all pieces into PowerBead Pro Tubes (Qiagen #19301), each containing one 5 mm stainless steel bead (Qiagen #69989). ProcartaPlex Cell Lysis Buffer (Thermo Fisher Scientific #EPX-99999-000) was added to the tubes at a ratio of 300 µL per 100 mg of tissue. Samples were homogenized using the Bead Mill 24 Homogenizer (Fisher Scientific) at 5 m/s for 1 min. After homogenization, the lysates were centrifuged at 16,000 × g for 10 min at 4°C and the supernatants were collected. The concentrations of colon homogenates were determined using the Pierce Dilution-Free Rapid Gold BCA Protein Assay Kit (Thermo Fisher Scientific #A55860) and normalized to 4.5 mg/mL with PBS. Final colon homogenates were stored at -80°C until assay.

On the day of the assay, bone marrow sera and colon homogenates were thawed on ice and pre-cleared by centrifugation at 10,000 × g for 10 min at 4°C. Cytokine levels were quantified using the ProcartaPlex™ Mouse Immune Monitoring Panel 48-Plex (Thermo Fisher Scientific #EPX480-20834-901) according to the manufacturer’s instructions. The assay was performed using a Luminex™ 200™ Instrument System (xMAP^®^ Technology) with xPonent software (v.4.3.309.1), and the analysis was performed by ProcartaPlex^TM^ Analysis App (Thermo Fisher Scientific).

### Isolation of mouse colonic lamina propria lymphocytes

Colons were harvested from mice immediately after sacrifice and kept on ice in PBS supplemented with 2% FBS. Connective tissues and fat were carefully removed, and the colons were flushed with ice-cold PBS containing 2% FBS until the lumen was free of stool. Colons were then cut open longitudinally and washed twice in ice-cold PBS containing 2% FBS. To remove epithelial and intraepithelial cells, the opened colons were shaken in 15 mL of EDTA-DTT buffer (1 mM DTT, 1 mM EDTA, 2% FBS in pre-warmed PBS at 37°C) in 50 mL conical tubes for 15 min at 250 rpm and 37°C. Following vigorous vortexing at maximum speed for 10 s, the partially digested colons were washed twice in ice-cold RPMI to remove residual EDTA and DTT. To isolate lamina propria lymphocytes (LPLs), colons were transferred into 50 mL conical tubes containing 5 mL of digestion buffer (100 µg/mL DNase I, 100 U/mL Collagenase I, 2% FBS in pre-warmed RPMI at 37°C) and shaken at 250 rpm for 10-15 min at 37°C. The digested colons were filtered through 100 µm mesh (Fisher Scientific #0877119) into 50 mL conical tubes. The original digestion tubes were washed with an additional 10 mL ice-cold PBS and filtered into the same conical tubes. The filtered digested suspensions were centrifuged at 450 × g for 10 min at 4°C. The pellets were resuspended in 5 mL of 40% Percoll solution (prepared by diluting 80% Percoll solution with RPMI and supplemented with 2% FBS at 20-22°C) in 15 mL conical tubes. Using Pasteur pipettes, 2.5 mL of 80% Percoll solution (80% Percoll, 10% 10× PBS, 10% ddH₂O at 20-22 °C) was carefully underlaid beneath the 40% layer. These were centrifuged at 860 × g for 20 min at 21°C with the lowest acceleration speed and no brake. After centrifugation, LPLs were collected at the interface between the 40% and 80% Percoll layers and washed with 10 mL of ice-cold PBS. The washed LPL single cell suspensions were then processed for flow cytometry analysis.

### Flow cytometry analysis of mouse progenitor populations and immune cells

Femora, tibiae, spleens, and mesenteric lymph nodes (mLNs) were collected immediately after mouse sacrifice and stored in ice-cold PBS. Bone marrow cells were isolated by cutting both ends of the femora and tibiae and flushing with ice-cold PBS through 100 µm filters. All organs were mechanically dissociated by gently pressing through 100 µm filters using the plunger end of 3 mL syringes. The resulting cell suspensions were treated with red blood cell lysis buffer (Abcam #ab204733) at room temperature for 1-3 min, followed by neutralization with PBS. Lineage^-^ cells from bone marrow were isolated using the Mouse Direct Lineage Cell Depletion Kit (Miltenyi #130-110-470), following the manufacturer’s instructions, for downstream hematopoietic stem and progenitor cell analysis. Total BM cells were used separately for ILCP analysis.

Cells isolated from BM, colons, spleens and mLNs were first stained with the LIVE/DEAD Fixable Blue Dead Cell Staining Kit (Thermo Fisher Invitrogen #L23105) for 30 min on ice, protected from light. After washing with MACS buffer, cells were incubated with the anti-mouse CD16/32 antibodies (Biolegend #101302) at 4°C for 10 min. This Fc receptor blocking step was omitted for BM samples analyzed for hematopoietic stem and progenitor cell populations, excluding ILCPs. Without an additional wash, the surface antibody cocktail was added and incubated for 30 min at 4°C in the dark, followed by 2 washes with MACS buffer. For intracellular staining, fixation and permeabilization were performed using the eBioscience™ Foxp3 / Transcription Factor Staining Buffer Set (Thermo Fisher Invitrogen #00-5523-00), according to the manufacturer’s instructions. Intracellular antibodies were added in Permeabilization Buffer and incubated for 0.5-16 h at room temperature in the dark. Cells were then washed with Permeabilization Buffer and resuspended in ice-cold MACS buffer for analysis. Stained cells were analyzed on either the Aurora flow cytometer using SpectroFlo^®^ software (Cytek Biosciences) or the LSRFortessa™ X-20 Cell Analyzer using FACSDiva™ software (BD Biosciences). Data analysis was performed using FlowJo (v10.10.0, BD Biosciences). A complete list of antibodies used is provided in **Supplementary Table 7**.

### Generation and stimulation of bone marrow-derived macrophages

Bone marrow cells from control and DSS-treated mice were prepared as described above. Following red blood cell (RBC) lysis, the cells were resuspended in 10 mL of L929-conditioned medium^79^ and plated onto 10 cm tissue culture-treated plates. Cultures were maintained at 37°C with 5% CO_2_. On day 1, non-adherent precursor cells were collected and transferred to 15 cm petri dishes for continued culture. Fresh L929-conditioned medium was added on day 1 and day 4, and the cells were left undisturbed for a total of 7 days. On day 7, cells were washed twice with PBS, then incubated on ice for 10 min with 5 mM EDTA in PBS. Following incubation, cells were scraped, collected, washed once with ice-cold PBS, and replated in 6-well tissue culture-treated plates at a density of 1.5 × 10⁶ cells per well. Bone marrow-derived macrophages (BMDMs) were cultured for an additional 4 days in complete RPMI medium—supplemented with 10% FBS, 200 µM GlutaMAX, 1% Penicillin-Streptomycin, 1% Non-Essential Amino Acids, 100 µM Sodium Pyruvate, 10 mM HEPES, and 55 µM β-mercaptoethanol—with interleukin-3 (IL-3; PeproTech #213-13) and M-CSF (PeproTech #315-02) at 5 ng/mL each. On day 11, BMDMs were stimulated with murine TNF-α (PeproTech #315-01A) at 10 ng/mL for 0, 30, or 60 min. After stimulation, cells were washed twice with ice-cold PBS, and 350 µL of RLT Lysis buffer (Qiagen #79216) was added per well. Cell lysates were collected into 1.5 mL RNase-free microcentrifuge tubes after scraping on ice and stored at -80°C until RNA extraction.

### BMDM RNA extraction, cDNA synthesis and quantitative PCR analysis

Total RNA was extracted from BMDM cell lysates using the RNeasy Mini Kit (Qiagen #74106) according to the manufacturer’s instructions. RNA concentration and purity were measured with a NanoDrop 1000 spectrophotometer (Thermo Fisher Scientific). cDNA was synthesized from 200 ng of total RNA using the High-Capacity cDNA Reverse Transcription Kit (Thermo Fisher Scientific #43-688-13), following the manufacturer’s protocol. Quantitative PCR (qPCR) was performed on 1:10 diluted cDNA reactions using the PowerUp™ SYBR™ Green Master Mix (Thermo Fisher Scientific #A25778) on a QuantStudio 6 Flex Real-Time PCR System (Thermo Fisher Scientific). The following primers were used for qPCR: *Gapdh* (forward 5′-CTGACGTGCCGCCTGGAGAAAC-3′, reverse 5′-CCCGGCATCGAAGGTGGAAGAGT-3′), *Il6* (forward 5′-GTTCTCTGGGAAATCGTGGA-3′, reverse 5′-TTTCTGCAAGTGCATCATCG-3′), and *Cxcl10* (forward 5′-TCATCCTGCTGGGTCTGAGT-3′, reverse 5′-ATCGTGGCAATGATCTCAACAC-3′). Gene expression was normalized to *Gapdh*, and relative expression levels were calculated using the 2^−ΔΔCt method.

### BMDM transwell migration assay

BMDMs, generated as described above, were harvested on day 7 for transwell migration assay. After a single wash with PBS, each 15 cm plate was replenished with 20 mL of complete RPMI without FBS and incubated at 37°C with 5% CO_2_ for 4-6 h for cell starvation. Following starvation, cells were washed once with PBS and gently scraped into 50 mL conical tubes. 3 × 10^6^ cells were separated for each sample and centrifuged at 300 × g for 5 min at 4°C. Cell pellets were resuspended in 3 mL of migration buffer (RPMI supplemented with 10 mM HEPES and 0.1% BSA). 1 × 10^5^ cells in 100 µL buffer were carefully added to the upper chamber of each transwell insert (8 μm pore size; Corning #3422) and incubated at 37°C with 5% CO_2_ for 10 min to allow cell settling. Then, 600 µL of migration buffer containing either 1% FBS or 100 ng/mL CXCL12 (PeproTech #250-20A) was added to the lower chamber without introducing bubbles and incubated at 37°C with 5% CO_2_ for 8 h. After incubation, the top side of the inserts was gently cleaned with a cotton-tipped applicator (VWR #500011-081) to remove non-migrated cells. Inserts were then transferred to new 24-well plates containing 1 mL of 70% ethanol per well and fixed for 10-15 min at room temperature. Subsequently, inserts were air-dried for 20-25 min before being transferred to another 24-well plate containing 600 µL of 1 µg/mL DAPI (Thermo Fisher Scientific #D1306) for 10 min at room temperature, protected from light. Stained inserts were washed three times with 1 mL of PBS and transferred to new plates containing 900 µL of molecular grade water, followed by adding 200 µL of molecular grade water onto the membrane. Inserts were stored at 4°C in the dark until imaging. Imaging was performed using an EVOS FL Imaging System (Thermo Fisher Scientific) with a 10× objective. Three representative areas per insert were imaged and analyzed using ImageJ2 (v2.14.0/1.54f) to quantify the mean number of migrated cells.

### Mouse BM L86K sorting

Mouse bone marrow was harvested and lineage^-^ cells were isolated as described above. The resulting cells were stained with antibodies against CD86 (1:100, APC / FITC, Biolegend #105012 / 105005) and c-Kit (1:100, PE/Cyanine7, Biolegend #105814). Cells were submitted to the Flow Cytometry Core Facility at WCM for DAPI staining (Thermo Fisher Scientific #D1306) to exclude dead cells. Live Lin^-^ CD86^+^ c-Kit^+^ (L86K) cells were sorted using a FACSymphony™ S6 Cell Sorter (BD Biosciences) for downstream RNA-Seq and ATAC-Seq.

### Mouse BM L86K and BMDM RNA-Seq

Total RNA was extracted from 20,000 to 70,000 sorted BM L86K cells using the RNeasy Plus Micro Kit (Qiagen #74034), according to the manufacturer’s protocol. RNA samples were submitted to the GRCF at WCM for QC, library preparation, and sequencing. SMART-Seq® v4 Ultra® Low Input RNA Kit (Takara Bio) was used to prepare the libraries for sequencing on an Illumina NovaSeq X Plus platform. Separately, total RNA samples from BMDMs were submitted to the Integrated Genomics Operation Core at MSKCC for library preparation and sequencing. BMDM libraries were generated using the Watchmaker mRNA (polyA) library chemistry and sequenced on an Illumina NovaSeq 6000 instrument. The pre-processing of raw RNA-Seq FASTQ files was performed using the nf-core/rnaseq pipeline (v3.17.0), containerized with Singularity to ensure reproducibility. The workflow included quality assessment with FastQC and MultiQC, adapter trimming with TrimGalore, and alignment to the mm39 reference genome using STAR. Pseudoalignment and quantification were performed using tools such as Salmon, and transcript counts were aggregated to the gene level for downstream normalization and analysis. A normalized feature count matrix was used for subsequent analyses. PCA was performed on variance-stabilized data to visualize sample clustering and assess the primary sources of variation across experimental conditions. Differential gene expression analysis was then conducted using the DESeq2 package, applying the lfcShrink function to obtain more accurate fold-change estimates. To interpret the biological significance of these changes, GO over-representation analysis was performed using the clusterProfiler package on lists of significantly differentially expressed genes.

### Mouse BM L86K ATAC-Seq

ATAC-Seq libraries were generated from 10,000 to 40,000 sorted BM L86K cells using the Omni-ATAC protocol^80^ and sequenced on an Illumina NovaSeq X Plus platform. ATAC-Seq FASTQ files were processed using an in-house nextflow pipeline as previously described^81^. Peaks were called using MACS2 to generate narrowPeak files for each sample. A unified consensus peak set was then built using the rtracklayer and GenomicRanges packages, merging overlapping regions. Read counts within these peaks were quantified using Rsubread, creating a count matrix for differential analysis with DESeq2. Differentially accessible regions were identified following a variance-stabilizing transformation for PCA, using a design formula of ∼ Condition and applying a Benjamini-Hochberg adjusted *P*-value cutoff of < 0.05. Functional interpretation of consensus peaks was performed by annotating them to the nearest gene using ChIPseeker and the TxDb.Mmusculus.UCSC.mm39.knownGene database. Finally, GO enrichment analysis (Biological Process) was performed on DAP-associated genes using clusterProfiler to understand biological functions linked to chromatin accessibility changes. The findMotifsGenome.pl script from the HOMER suite^72^ was used to identify TF binding motifs enriched within differentially accessible regions. The analysis was performed on the bed files of significantly upregulated and downregulated peaks for each condition. To control for sequence composition bias inherent to open chromatin, the complete set of consensus peaks was used as a custom background. The analysis was conducted using the mm39 mouse reference genome with the -size given parameter to use the precise coordinates of the input peaks.

### Cytokine-based and cross-species comparison of shared transcriptional and regulatory programs in HSC/MPP

DEGs from BM L86K cells (HSC/MPP) isolated from DSS-treated mice (DSS vs. Control) were intersected with public RNA-Seq data from HSCs treated *in vivo* with TNF for 3 hours^51^ (TNF vs. Control; GEO: GSE115403) to identify shared cytokine-responsive transcriptional programs (log_2_FC > 0, adjusted *P* < 0.05). In addition, DEGs from mouse BM L86K cells (DSS vs. Control) and from human HSC/MPP (CD vs. HC) were compared to identify conserved transcriptional signatures between murine colitis and human CD. Mouse gene symbols were mapped to their corresponding human orthologs using the Mouse Genome Informatics vertebrate homology report, and only genes with high-confidence 1:1 orthologs were retained for comparative analysis. The resulting orthologous mouse DEGs were intersected with the human DEG dataset. Concordance of transcriptional changes was assessed by correlating log_2_FC of shared genes between the two species. Shared DEGs between mouse colitis and human CD were defined as genes exhibiting significant differential expression in both datasets (log_2_FC > 0, adjusted *P* < 0.05).

An integrated cross-species analysis was performed to identify conserved regulatory programs between murine colitis and human CD by comparing TF motif enrichment in mouse BM L86K cells with inferred TF activity in human HSC/MPP. In the mouse dataset, TF motifs enriched within DSS-induced differentially accessible regions were identified using HOMER. HOMER motif annotations were standardized and mapped to their corresponding human TF orthologs to enable direct comparison with human data; motifs that could not be confidently assigned to a specific human TF were excluded. Curated mouse motif enrichment statistics (HOMER enrichment *P* values) were then intersected with differential TF activity scores derived from chromVAR deviation analysis in human HSC/MPP.

### Generation of bone marrow chimeric mice

7–8-week-old CD45.1^+^ recipient mice were lethally irradiated with two doses of 4.5/5 Gy each, administered 15 hours apart, using an X-ray irradiator (Rad Source Technologies, RS2000). Approximately 5 hours after the second irradiation, mice were retro-orbitally injected with 2 × 10⁶ total bone marrow cells in 100 µL PBS, isolated from CD45.2^+^ donor mice. For generation of mixed bone marrow chimeras, lineage^-^ cells from CD45.1^+^ and CD45.1^+^/2^+^ donors were mixed at a 1:1 ratio, totaling 1-2 × 10^5^ cells in 100 µL of PBS before transplanting to lethally irradiated CD45.2^+^ recipients. Recipient mice were maintained on Sulfatrim chow for 2 weeks and allowed to recover for 8 weeks prior to downstream analyses.

For reconstitution assessment, 3-4 drops of submandibular blood (100-200 µL) were collected into 1.5 mL microcentrifuge tubes containing 50 µL 0.5 M EDTA. After brief centrifugation, 1 mL ice-cold PBS was added, and cells were pelleted at 450 × g for 5 min at 4°C. RBCs were lysed for 5–8 min at room temperature, followed by a PBS wash; samples with residual RBCs underwent a second lysis. Cells were resuspended in MACS buffer and incubated with anti-mouse CD16/32 (Fc block), followed by staining with antibodies against CD45.1 (1:200, FITC, Biolegend #110705) and CD45.2 (1:200, APC/Cyanine7, Biolegend #109823). Cells were then resuspended in 7-AAD Viability Staining Solution to exclude dead cells. Successful hematopoietic reconstitution (>95% donor congenic marker expression) was confirmed by flow cytometry analysis prior to further experimentation.

### Histology

Colons were isolated from mice and flushed with ice-cold PBS after sacrifice. Cleaned colons were coiled into a Swiss roll on Whatman paper, then fixed in 4% paraformaldehyde (PFA; Electron microscopy Sciences #15700) at 4°C for 6-12 h. Following fixation, colons were washed three times with PBS and dehydrated in 70% ethanol. Paraffin embedding, sectioning and H&E staining were performed by MSKCC Molecular Cytology Core Facility. Two representative sections per sample were imaged and blindly evaluated for colitis histopathology by two independent investigators in the Department of Pathology and Laboratory Medicine at WCM, using a previously described scoring system^82^ with modifications, as detailed in **Supplementary Table 5**. Histology evaluation and generation of representative images were performed using QuPath (v0.5.1).

### Statistics

Statistical tests were performed as appropriate and are specified in the corresponding figure legends. A *P*-value < 0.05 was considered statistically significant. *P*-values were adjusted for multiple comparisons when applicable. Analyses were performed using Prism 10 (GraphPad Software, Inc.) and R (R Foundation for Statistical Computing).

## Code and Data Availability Statement

Custom code used for data processing, analysis, and visualization in this study has been deposited in a public repository (Zenodo: 10.5281/zenodo.18316889). Raw sequencing data generated from mouse BM L86K cells and BMDMs, as well as processed data files from human HSPCs and PBMCs have been deposited in GEO (GSE317802). Due to study participant confidentiality concerns, raw sequencing data from human samples cannot be publicly released but will be made available to investigators from the corresponding authors upon reasonable request and following execution of a coded research data use agreement. Publicly available datasets used in this study are referenced by their corresponding accession numbers in the Methods section.

## Acknowledgements

We thank Mythili Ketavarapu for consultation on single-cell multiomic data preprocessing, and other members of the Josefowicz and Niec Laboratories for insightful discussions and support. The authors gratefully acknowledge the Genomics Resources Core Facility and the Flow Cytometry Core Facility at WCM, as well as the Integrated Genomics Operation Core and Molecular Cytology Core Facility at MSKCC.

## Author Contributions

Conceptualization: C.J., J.G.C., S.Z.J., R.E.N.

Methodology: C.J., J.G.C., S.Z.J., R.E.N.

Data acquisition: C.J., J.G.C., M.D., M.H.L., A.S., D.J.K., A.M.P., J.D.S.W., E.H., A.W.D., N.B.

Computational analysis: J.G.C., L.P., M.J.B., R.R.

Data curation: C.J., J.G.C.

Formal analysis: C.J., J.G.C., M.D.

Visualization: C.J., J.G.C., M.D., S.Z.J., R.E.N.

Clinical sample contribution: N.T., D.J.L., R.S.L.

Writing - original draft: C.J.

Writing - editing: C.J., J.G.C., S.Z.J., R.E.N.

Writing - review: All authors

Funding acquisition and supervision: S.Z.J., R.E.N.

---

**Extended Data Figure 1:**
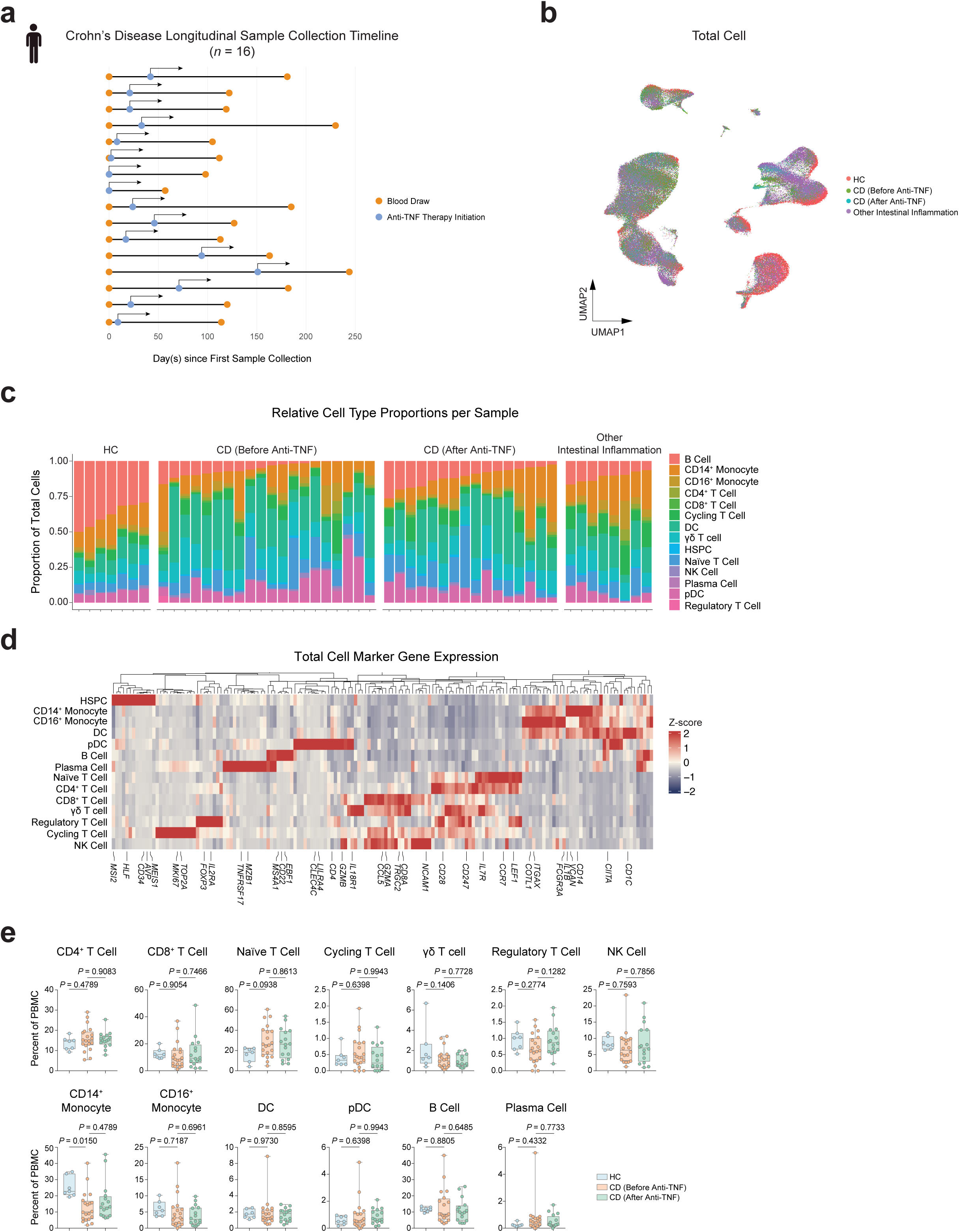
Cohort overview and circulating HSPC and immune cell profiling in Crohn’s disease. (a): Timeline of longitudinal sample collection from individuals with CD (*n* = 16). Each row represents one participant. Orange circles indicate blood draws, blue circles mark initiation of anti-TNF therapy. Arrows indicate therapy continuation beyond the time shown. (b): UMAP embedding of snRNA-Seq data from total cells with clinical group annotation. (c): Relative proportions of each annotated cell type per sample across clinical groups. (d): Heatmap of z-scored expression of canonical marker genes used to define HSPC and major immune cell types. (e): Boxplots of relative frequencies of major immune cell populations (excluding HSPCs) as a percentage of total PBMCs in HC, CD before anti-TNF, and CD after anti-TNF. (d): Two-sided Wilcoxon rank-sum test with Bonferroni correction; (e): One-way ANOVA with Dunnett’s multiple comparisons test. Data are individual data points with median (centre line) ± first and third quartiles (box limits) (e).

**Extended Data Figure 2:**
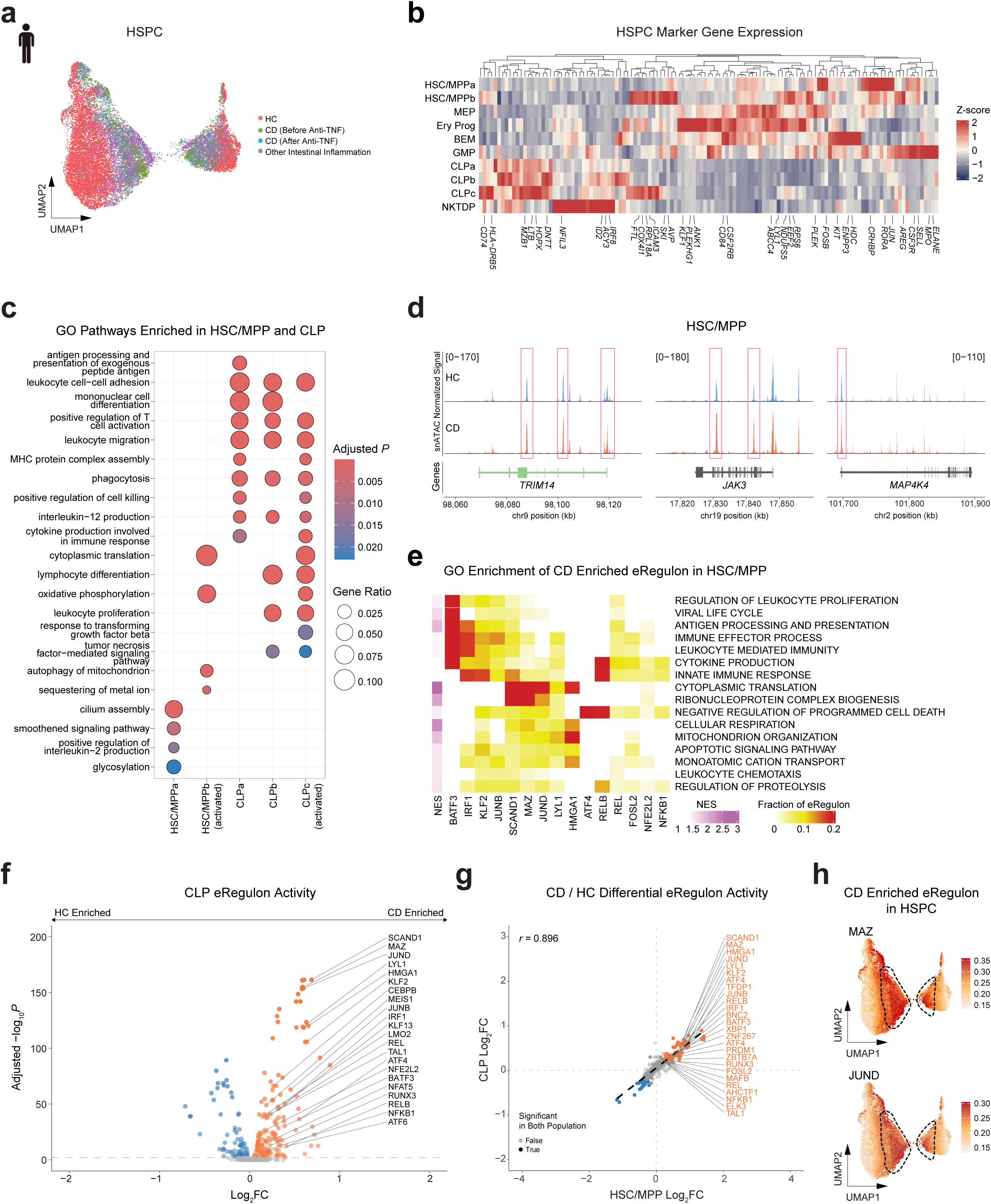
Heterogeneity and altered epigenetic and transcriptional regulatory networks in HSPC from individuals with Crohn’s disease. (a): UMAP embedding of snRNA data from HSPCs with clinical group annotations. (b): Heatmap of HSPC marker gene expression across annotated progenitor subsets. (c): Dot plot of enriched GO terms in HSC/MPP and CLP subsets. Dot size reflects the fraction of subset-enriched genes contributing to each GO term, and dot color indicates adjusted *P* values (adjusted *P* < 0.05). (d): Representative snATAC-Seq tracks in HSC/MPP at CD-enriched loci (*TRIM14*, *JAK3*, *MAP4K4*). (e): Heatmap of GO enrichment analysis of CD-enriched +/+ eRegulons in HSC/MPP. Color intensity indicates the normalized enrichment score (NES) for each GO term (left color bar) and the fraction of eRegulon target genes contributing to each GO term (right color bar). (f): Volcano plot of differential eRegulon activity in CLP from HC vs. CD. Representative +/+ eRegulons significantly upregulated in CD are labeled. Dashed line indicates adjusted *P* < 0.01. (g): Scatterplot showing log_2_FC (CD vs. HC) of +/+ eRegulon activity in HSC/MPP (x-axis) and CLPs (y-axis). Pearson correlation coefficient and linear regression trend line are shown. Adjust *P* < 0.01 was considered significant. (h): Feature plots of MAZ-regulated (top) and JUND-regulated (bottom) +/+ eRegulon activity in HSPCs. Dashed lines delineate HSC/MPPb and CLPc. (b/f/g): Two-sided Wilcoxon rank-sum test with Bonferroni correction; (c/e): one-sided hypergeometric test, adjusted by Benjamini-Hochberg FDR procedure.

**Extended Data Figure 3:**
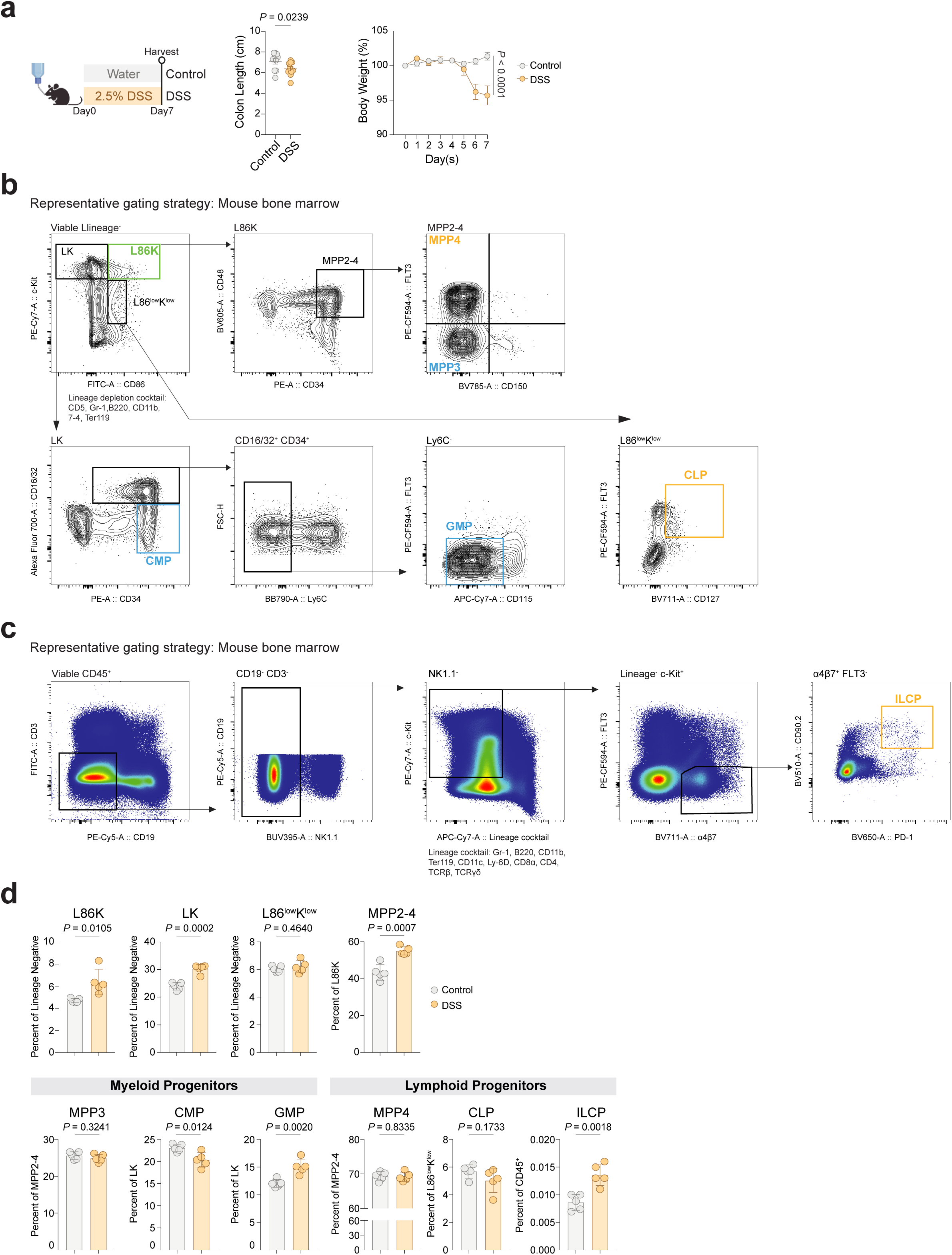
Flow cytometric analysis of HSPC alterations in DSS-induced colitis. (a): Experimental scheme for DSS-induced colitis model (left), with mice receiving 2.5% DSS in drinking water for 7 days (DSS) or normal water (Control). Colon length at day 7 (middle) and body weight change over the course of DSS treatment (right) are shown. *n* = 10 mice per group. (b): Representative flow cytometry gating strategy for mouse BM progenitors. (c): Representative flow cytometry gating strategy for mouse BM ILCP. (d): Frequencies of indicated BM HSPC populations (as in **Fig. 2c**) in control versus DSS-treated mice. *n* = 5 mice per group. Representative of two independent experiments. (a): Two-tailed Mann-Whitney *U* test (colon length), two-way ANOVA with Tukey multiple comparisons test (body weight); (d): Two-tailed unpaired *t*-tests. Data are individual values with mean ± s.e.m. (a) or mean ± s.d. (d).

**Extended Data Figure 4:**
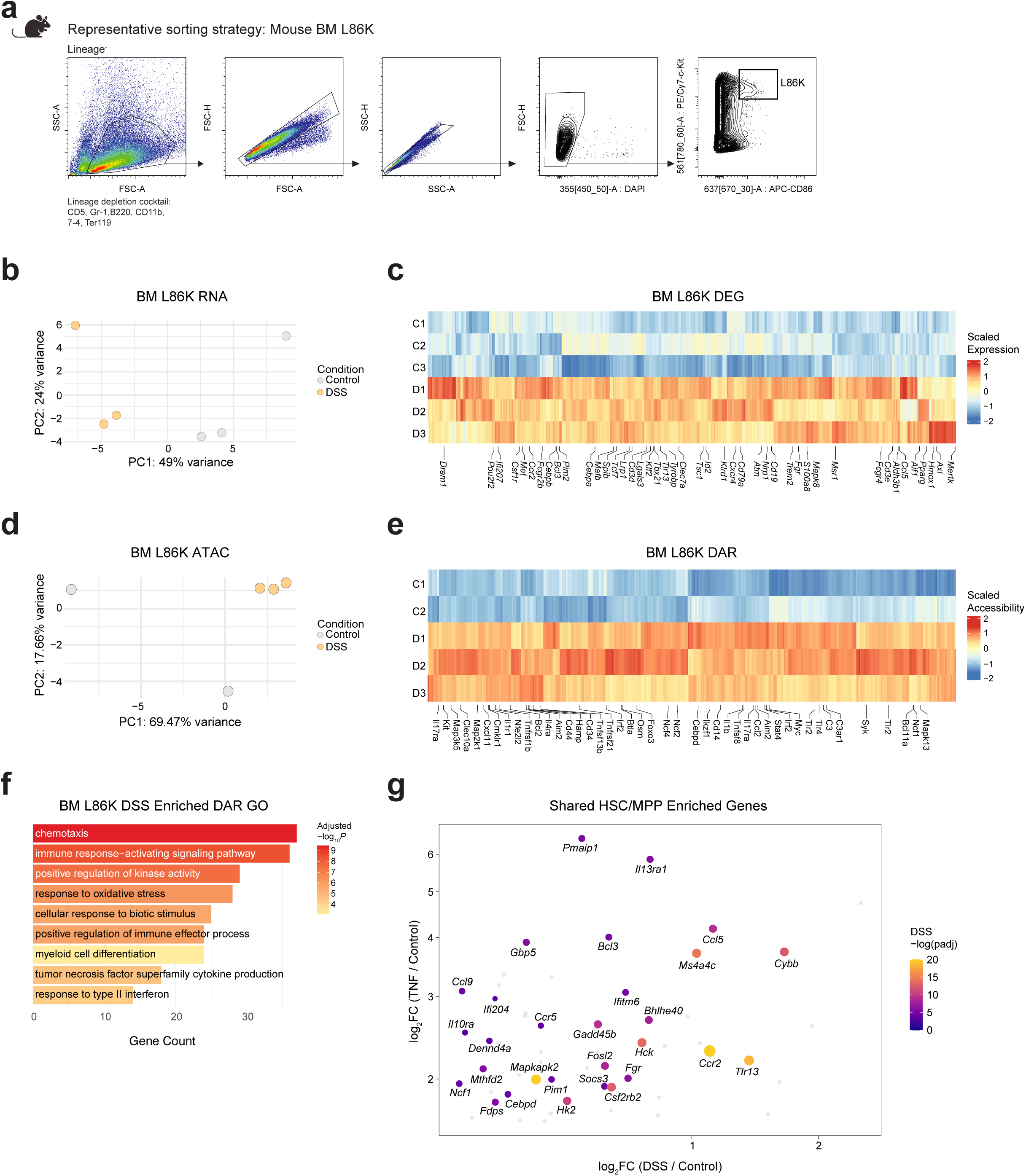
Transcriptomic and epigenomic profiling of BM HSC/MPP in DSS-induced colitis. (a): Representative flow cytometry sorting strategy for mouse BM L86K (HSC/MPP). (b): PCA of RNA-Seq profiles from BM L86K cells isolated from control and DSS-treated mice. Each dot represents one sample, with each sample pooled from 3 mice. (c): Heatmap of scaled expression of DEGs in BM L86K cells from control versus DSS-experienced mice. DEGs were defined by log_2_FC > 0.2 and adjusted *P* < 0.01. (d): PCA of ATAC-Seq profiles from L86K cells isolated from control and DSS-treated mice. Each dot represents one mouse. (e): Heatmap of scaled chromatin accessibility of differentially accessible regions (DARs) in BM L86K cells from control versus DSS-treated mice. Each column represents a locus associated with differential peak accessibility; multiple peaks may map to the same gene. DARs were defined by log_2_FC > 0 and adjusted *P* < 0.05. (f): Selected GO terms enriched among genes associated with DARs upregulated in DSS-experienced versus control BM L86K cells, ranked by gene count associating to each GO term. GO terms were filtered at adjusted *P* < 0.05. (g): Scatterplot of shared HSC/MPP-enriched genes (adjusted *P* < 0.05) comparing acute TNF-exposure^51^ (*in vivo* TNF treatment for 3 hours; y-axis: log_2_FC, TNF vs. control) and DSS-induced colitis (x-axis: log_2_FC, DSS vs. control). (c/e): Wald test, adjusted by Benjamini-Hochberg FDR procedure; (f): one sided hypergeometric test with Benjamini-Hochberg FDR correction.

**Extended Data Figure 5:**
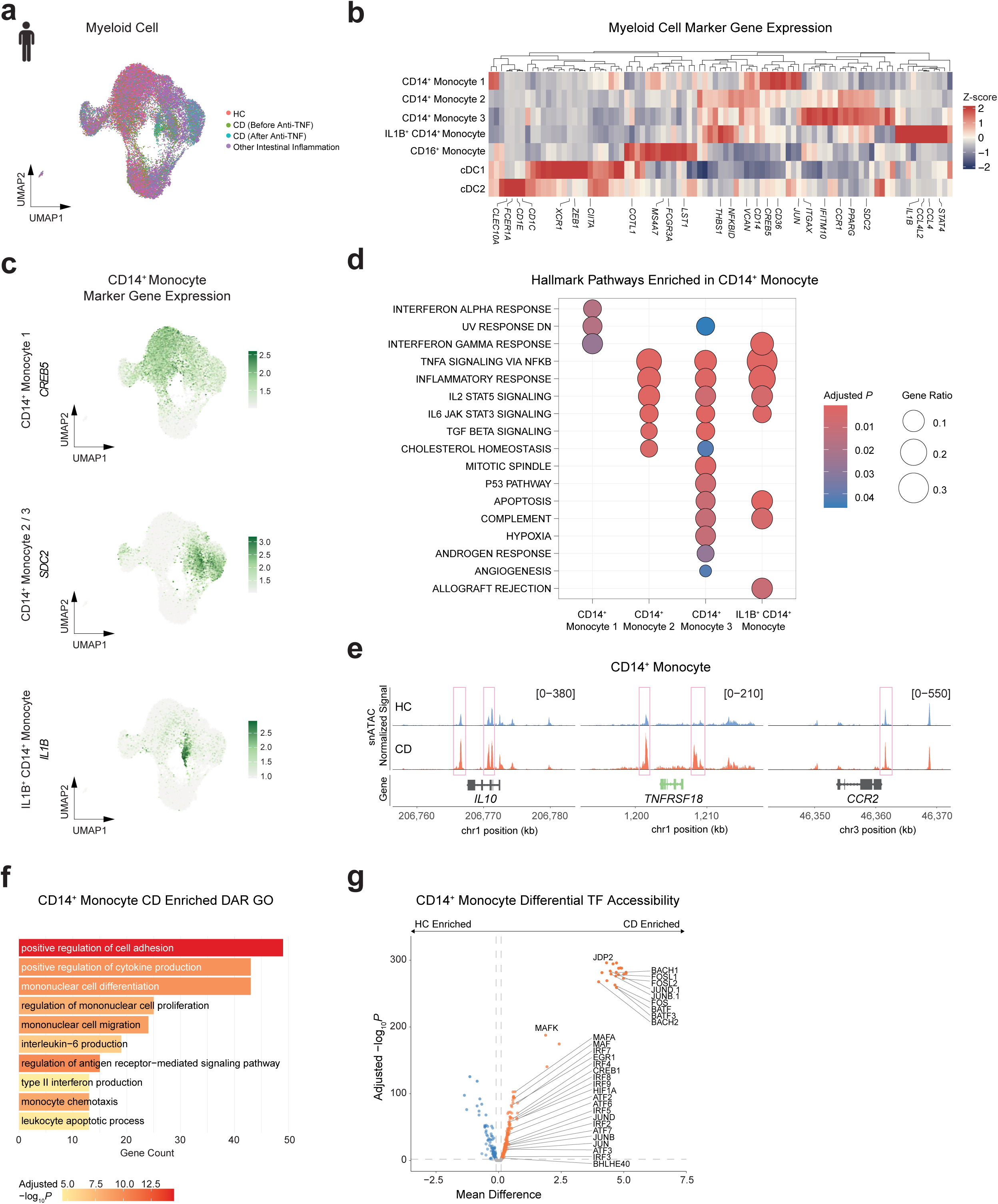
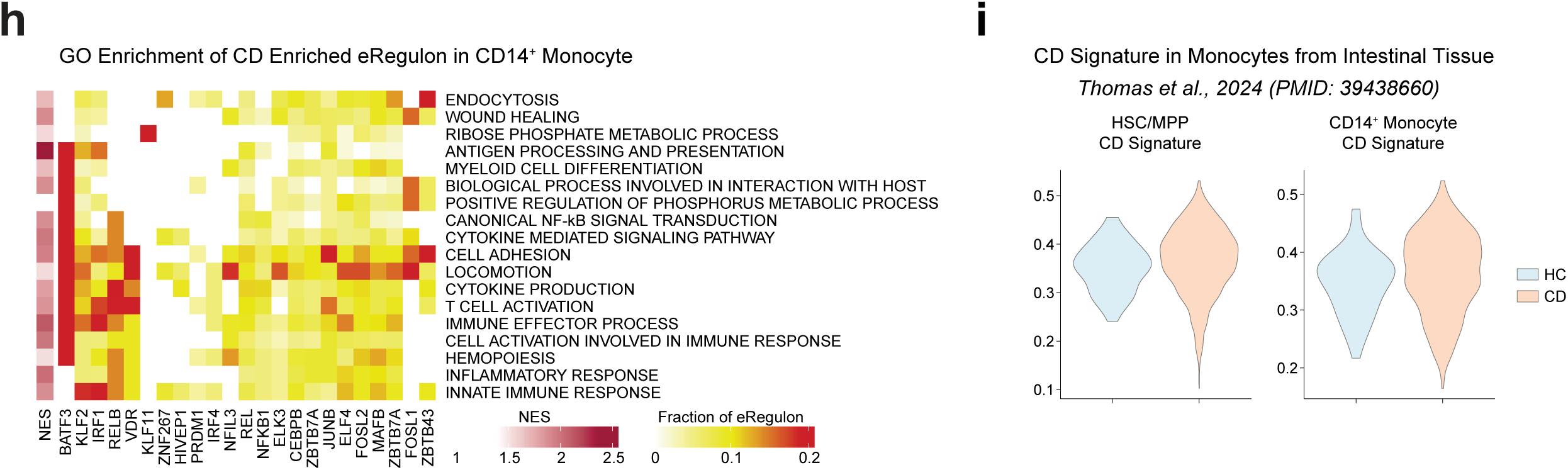
Epigenetic and transcriptional remodeling of myeloid cells in Crohn’s disease. (a): UMAP embedding of snRNA-Seq data from myeloid cells with clinical group annotation. (b): Heatmap of canonical myeloid marker gene expression across myeloid subclusters, including CD14^+^ monocytes, CD16^+^ monocytes, and DCs. (c): UMAP feature plots highlighting subset-specific marker gene expression within CD14^+^ monocytes, including *CREB5* (CD14^+^ monocyte 1), *SDC2* (CD14^+^ monocyte 2/3), and *IL1B* (IL1B^+^ CD14^+^ monocyte). (d): Hallmark pathway enrichment analysis of CD14^+^ monocyte subsets. Dot size denotes the ratio of subset-enriched genes contributing to each pathway, and color encodes adjusted *P* values (adjusted *P* < 0.05). (e): Genome browser tracks of snATAC-Seq signal at representative CD-enriched loci (*IL10*, *TNFRSF18*, *CCR2*) in CD14^+^ monocytes. (f): GO terms enriched among genes linked to significantly upregulated accessible regions in CD versus HC CD14^+^ monocytes. Curated GO terms are ranked by the number of genes contributing to each GO term. GO terms were filtered at adjusted *P* < 0.05. (g): Volcano plot of differential TF motif accessibility in CD14^+^ monocytes between HC and CD. Dashed vertical lines indicate |mean difference| > 0.1, and the dashed horizontal line indicates an adjusted *P* < 0.01. (h): Heatmap of GO enrichment analysis of CD-enriched +/+ eRegulons in CD14^+^ monocytes. Color intensity indicates the NES for each GO term (left color bar) and the fraction of eRegulon target genes contributing to each GO term (right color bar). (i): Violin plots of HSC/MPP and CD14^+^ monocyte CD-enriched signature projected onto intestinal monocytes from Thomas et al.^7^, showing relative expression between HC and CD. (b/g): Two-sided Wilcoxon rank-sum test with Bonferroni correction; (d/f/h): one sided hypergeometric test with Benjamini-Hochberg FDR correction.

**Extended Data Figure 6:**
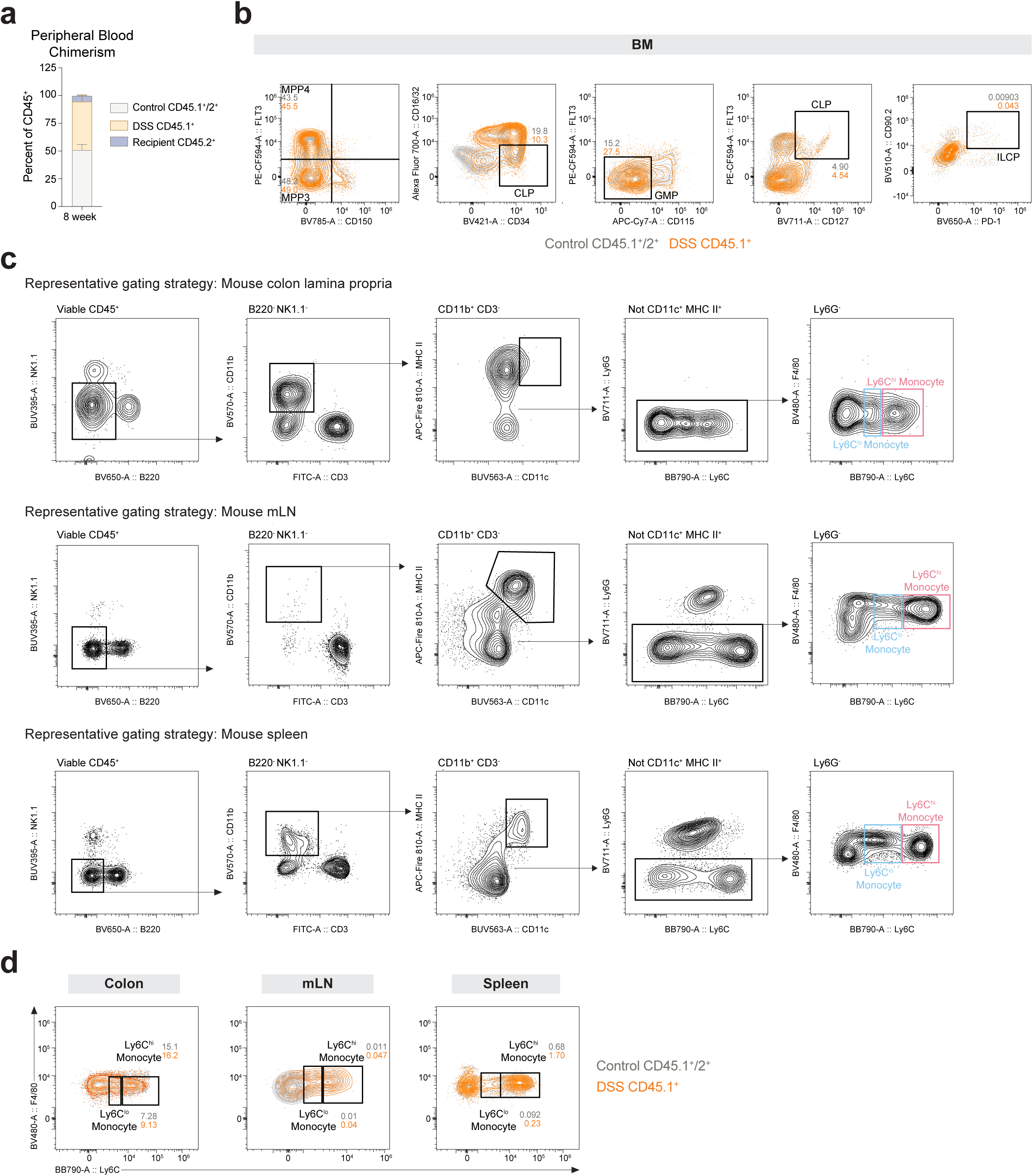
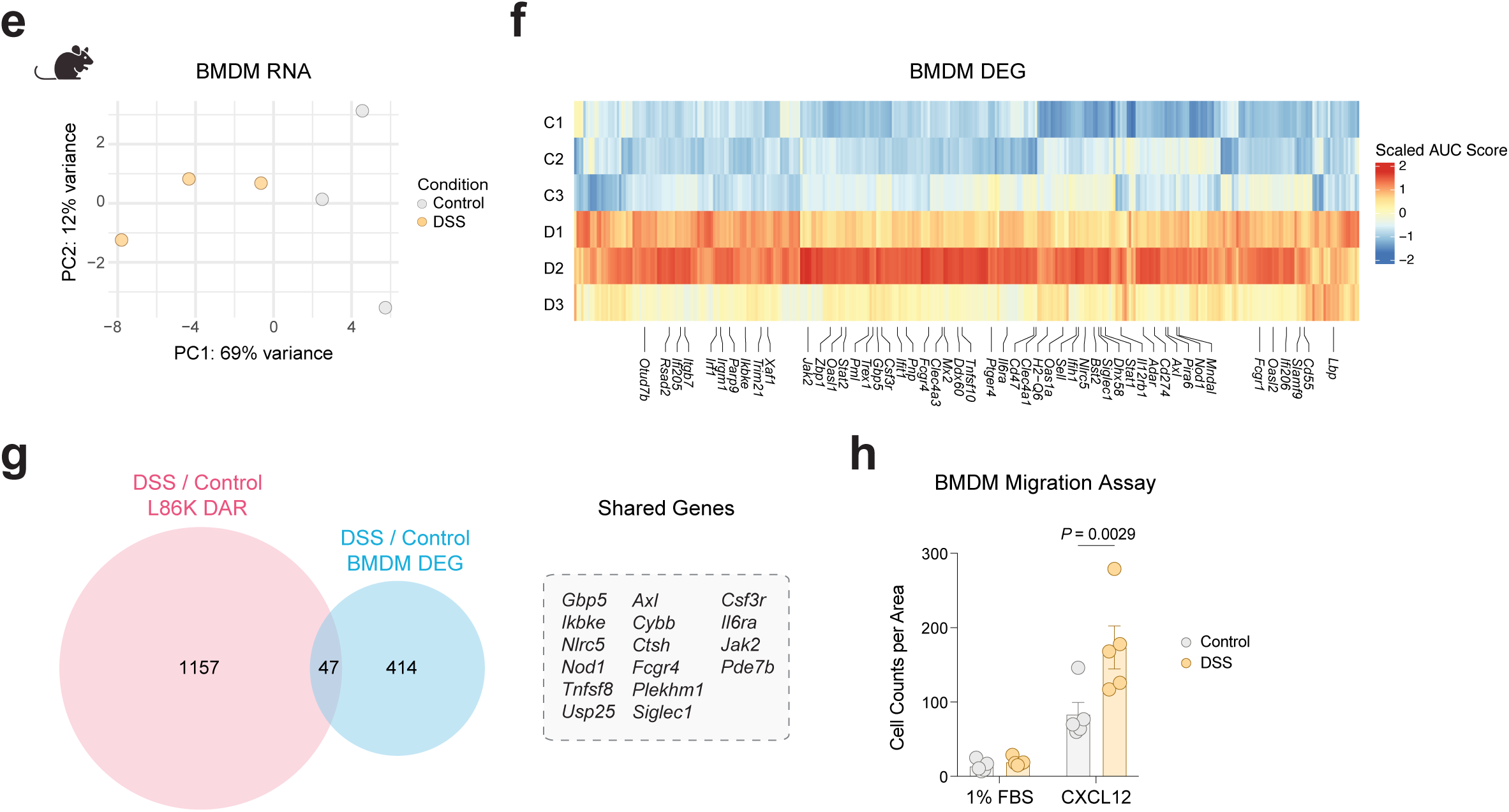
Progenitor reprogramming drives inflammatory monocyte and macrophage phenotypes in DSS colitis. (a): Peripheral blood chimerism at 8 weeks following transplantation of mixed BM Lineage^-^ cells from control (CD45.1^+^/2^+^) and DSS-treated (CD45.1^+^) donor mice into lethally irradiated CD45.2^+^ recipients, as in **Fig. 4a**. *n* = 10 recipients. Representative of two independent experiments. (b): Representative flow cytometry plots of BM progenitors, including MPP3, MPP4, CMP, GMP, CLP, and ILCP, from mixed chimeras as in **Fig. 4b**. (c): Representative gating strategies for Ly6C^lo^ and Ly6C^hi^ monocytes in colon lamina propria (top), mLN (middle), and spleen (bottom). (d): Representative flow cytometry plots of Ly6C^lo^ and Ly6C^hi^ monocytes in colon, mLN, and spleen, from mixed chimeras as in **Fig. 4c**. (e): PCA of RNA-Seq profiles from BMDMs derived from BM of control and DSS-treated mice. Each dot represents one sample from one mouse. (f): Heatmap of scaled expression of DEGs in BMDMs from control versus DSS-treated mice (adjusted *P* < 0.01). (g): Venn diagram of overlap between genes associated with increased chromatin accessibility in BM L86K (HSC/MPP) and upregulated genes in BMDMs from DSS-treated mice versus controls (adjusted *P* < 0.1). Representative overlapping genes are listed on the right. (h): Quantification of BMDM migration toward 1% FBS or 100 ng/ml CXCL12 using BMDMs generated from control or DSS-experienced mice. Each dot represents the mean number of migrated cells quantified from three imaging areas per sample. *n* = 5 mice per group. (f/g): Wald test, adjusted by Benjamini-Hochberg FDR procedure; (h): two-way ANOVA with Šídák’s multiple comparisons test. Data are mean ± s.e.m. (a) or individual data points with mean ± s.e.m. (h).

**Extended Data Figure 7:**
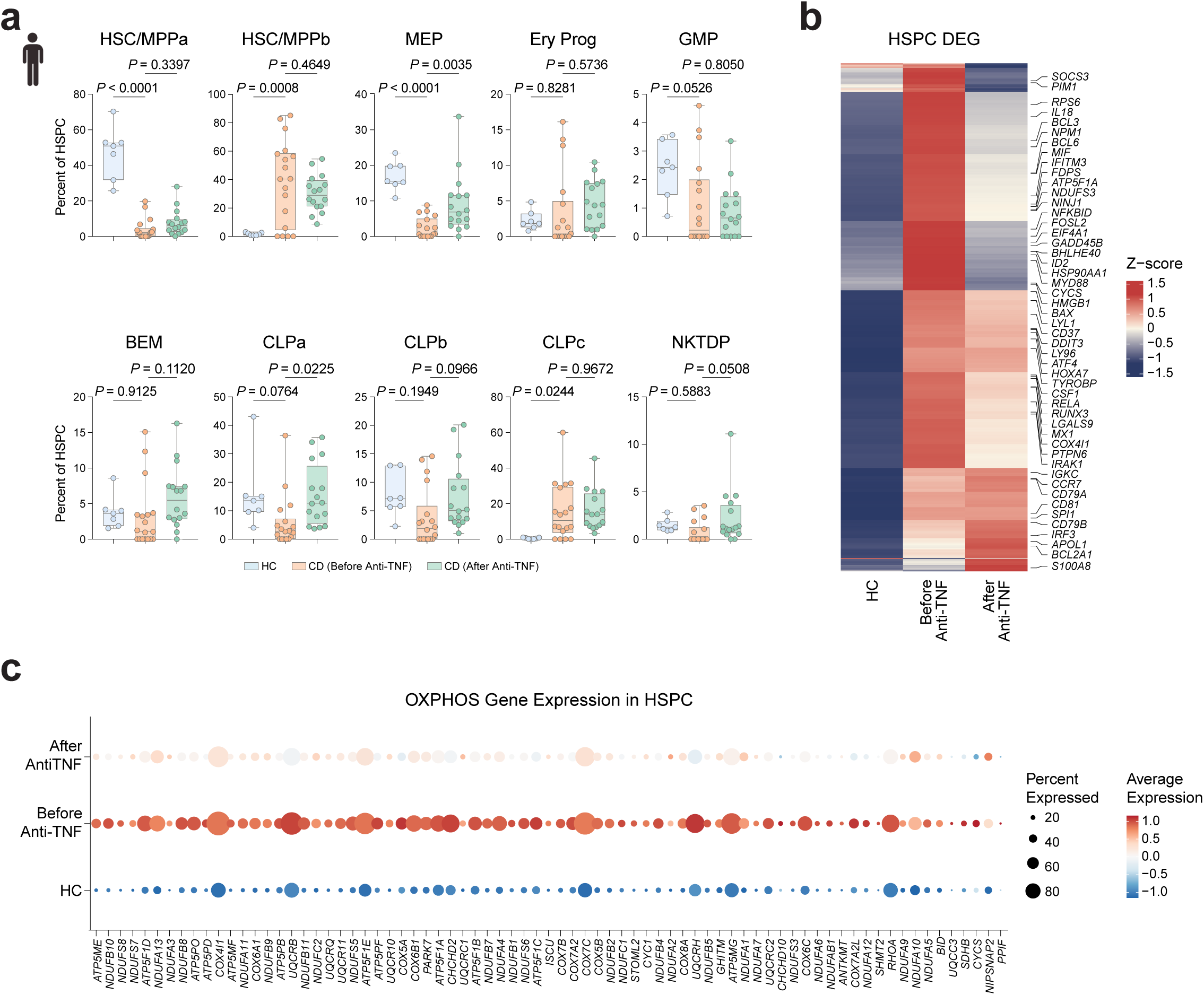
Anti-TNF therapy normalizes altered transcriptional and metabolic programs in HSPCs from Crohn’s disease. (a): Boxplots of HSPC subset frequencies across individual study participants in HC, CD before anti-TNF, and CD after anti-TNF. (b): Heatmap of z-scored expression of DEGs in HSPCs from HC, CD before anti-TNF, and CD after anti-TNF treatment. (c): Dot plot of curated OXPHOS gene expression in HSPCs across the three clinical groups. Dot size indicates the proportion of cells expressing each gene, and color intensity reflects scaled average expression. (a): One-way ANOVA with Dunnett’s multiple comparisons test; (b/c): pseudo-bulk DEG analysis by edgeR (log_2_FC > 0, FDR < 0.05, Benjamini–Hochberg correction). Data are individual data points with median (centre line) ± first and third quartiles (box limits) (a).

**Extended Data Table 1:**
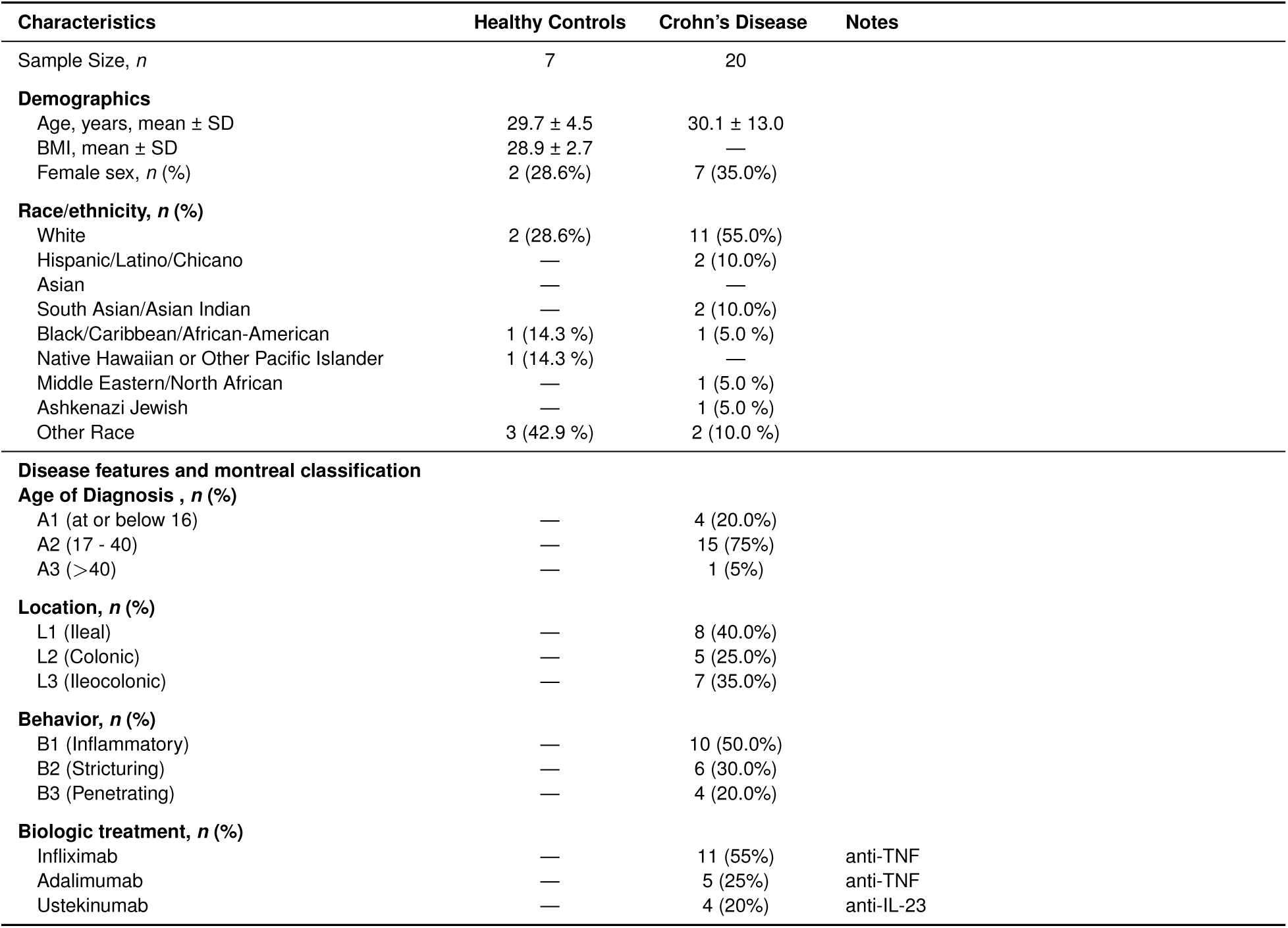
Demographic and clinical characteristics of study participants. Summary of demographics and clinical features for healthy controls (HC, *n* = 7) and individuals with Crohn’s disease (CD, *n* = 20). Variables include age, body mass index (BMI, available for HC only), sex, and self-reported race/ethnicity. Clinical features of CD participants are categorized by Montreal classification (age at diagnosis, disease location, and disease behavior). Biologic treatment status is indicated.

| **Characteristics** | **Healthy Controls** | **Crohn's Disease** | **Notes** |
|---|---|---|---|
| Sample Size, *n* | 7 | 20 |  |
| **Demographics** |  |  |  |
| Age, years, mean ± SD | 29.7 ± 4.5 | 30.1 ± 13.0 |  |
| BMI, mean ± SD | 28.9 ± 2.7 | — |  |
| Female sex, *n* (%) | 2 (28.6%) | 7 (35.0%) |  |
| **Race/ethnicity, *n* (%)** |  |  |  |
| White | 2 (28.6%) | 11 (55.0%) |  |
| Hispanic/Latino/Chicano | — | 2 (10.0%) |  |
| Asian | — | — |  |
| South Asian/Asian Indian | — | 2 (10.0%) |  |
| Black/Caribbean/African-American | 1 (14.3 %) | 1 (5.0 %) |  |
| Native Hawaiian or Other Pacific Islander | 1 (14.3 %) | — |  |
| Middle Eastern/North African | — | 1 (5.0 %) |  |
| Ashkenazi Jewish | — | 1 (5.0 %) |  |
| Other Race | 3 (42.9 %) | 2 (10.0 %) |  |
| **Disease features and montreal classification** |  |  |  |
| **Age of Diagnosis , *n* (%)** |  |  |  |
| A1 (at or below 16) | — | 4 (20.0%) |  |
| A2 (17 - 40) | — | 15 (75%) |  |
| A3 (>40) | — | 1 (5%) |  |
| **Location, *n* (%)** |  |  |  |
| L1 (Ileal) | — | 8 (40.0%) |  |
| L2 (Colonic) | — | 5 (25.0%) |  |
| L3 (Ileocolonic) | — | 7 (35.0%) |  |
| **Behavior, *n* (%)** |  |  |  |
| B1 (Inflammatory) | — | 10 (50.0%) |  |
| B2 (Stricturing) | — | 6 (30.0%) |  |
| B3 (Penetrating) | — | 4 (20.0%) |  |
| **Biologic treatment, *n* (%)** |  |  |  |
| Infliximab | — | 11 (55%) | anti-TNF |
| Adalimumab | — | 5 (25%) | anti-TNF |
| Ustekinumab | — | 4 (20%) | anti-IL-23 |

## Supplementary Tables

**Supplementary Table 1:** Differential gene expression, transcription factor accessibility, and eRegulon activity in human HSPC subsets.

**Supplementary Table 2:** Differential gene expression and chromatin accessibility in mouse HSC/MPP (L86K).

**Supplementary Table 3:** Differential gene expression, transcription factor accessibility, and eRegulon activity in human CD14^+^ monocytes.

**Supplementary Table 4:** Differential gene expression in mouse BMDM.

**Supplementary Table 5:** Histological scoring system for mouse colitis.

**Supplementary Table 6:** Differential gene expression in human total HSPCs.

**Supplementary Table 7:** Antibody list for human and mouse flow cytometry.

